# Experimental selection amplifies cell line misidentification across public sequencing archives

**DOI:** 10.64898/2026.11.27.769708

**Authors:** Ding Wang, Junru Jin, Jianbo Qiao, Leyi Wei, Shu Wu, Qiang Liu

**Affiliations:** New Laboratory of Pattern Recognition (NLPR), State Key Laboratory of Multimodal Artificial Intelligence Systems (MAIS), Institute of Automation, Chinese Academy of Sciences, Beijing, China; School of Artificial Intelligence, University of Chinese Academy of Sciences, Beijing, China; School of Software, Shandong University, Jinan, China; Faculty of Applied Sciences, Macao Polytechnic University, Macao SAR, China; Engineering Research Centre of Applied Technology on Machine Translation and Artificial Intelligence, Macao Polytechnic University, Macao SAR, China

## Abstract

Misidentification of human cell lines in public sequencing archives is widely assumed to sit near 1–2%. By streaming small read slices from archived runs against claimed genotypes, we found 11.6% misidentification across 1,194 probability-sampled Sequence Read Archive studies, nearly tripling from 4.3% through 2016 to 12.8% in 2021–2026, alongside 10–12% across ARCHS4, ChIP-Atlas, whole-genome and multi-omic cohorts and 0% in ENCODE and inbred mice. Over 80% of errors are complete replacements driven by experimental selection: faster-growing, drug-resistant or lentiviral HEK293-family contaminants present at low levels in control arms sweep treated cultures and persist for years within institutions. These swaps span ≥525 papers, erase targeted *KRAS* alleles, dominate differential expression and chromatin peaks, and compound with automated annotation errors in scBaseCount (22.3%). We release linegate, checking 1,055 lines from 84 megabytes in 3.6 minutes, alongside 131,722 sample-level verification calls.

## Introduction

Once a cell line sequencing study enters the Sequence Read Archive (SRA), the European Nucleotide Archive (ENA)^1^ or the Gene Expression Omnibus (GEO), automated pipelines rapidly harvest its runs by metadata label into expression atlases such as ARCHS4^2^, DEE2^3^ and recount3^4^, epigenome compendia such as ChIP-Atlas^5^, perturbation databases such as RummaGEO^6^, single-cell repositories curated by large-language-model (LLM) agents such as scBaseCount^7^ that train virtual-cell models^8^, and pretraining corpora for transcriptome foundation models^9,10^. Unlike a vial in a laboratory freezer, a deposited run becomes shared scientific infrastructure, and every downstream resource inherits whatever cell line name was attached to the record.

Cross-contamination and mislabelling of immortalized human cell lines^11–13^ have been recognized since HeLa contamination was uncovered more than half a century ago^14,15^. The community built three safeguards: problem-line registries maintained by the International Cell Line Authentication Committee (ICLAC) and Cellosaurus^14,16^, journal and funder mandates for short tandem repeat (STR) profiling^17–20^, and post-publication correction or retraction^21^. Audits of curated pharmacogenomic panels^22–24^, selected GEO series^25^ and consortium collections^26,27^ reported discordance of only 1–2%, reinforcing the impression that archival misidentification is largely solved.

Whether that low rate holds across ordinary investigator-initiated submissions, and whether replacements strike randomly or preferentially hit the perturbed arm carrying a study’s biological claim, has remained untested. Recent reports noted 5.1% sample-level discordance across bulk runs^28^ and automated tissue-label errors in single-cell repositories^29^, yet neither established a study-level probability sample, traced how replacements emerge within experiments or quantified how mislabelled runs affect published conclusions and biological AI pipelines. Existing genotype- and expression-based verification tools^26,27,30–36^ were built primarily for closed-panel matching on full local files rather than streaming verification across RNA, chromatin and genome assays when the true contaminant may be an unlisted human donor or another species.

Here we introduce linegate, an open-world single-reference verifier that authenticates a public run from ∼84 megabytes of streamed reads using only the claimed line’s genotype, and apply it across 11 cohorts and archive-wide scans of ARCHS4, ChIP-Atlas and scBaseCount. Roughly one in nine contemporary bulk studies sequenced cells other than the labelled line, nearly triple the rate a decade ago. We show that experimental selection inside the incubator amplifies faster-growing, drug-resistant or viral-packaging contaminants specifically in treated arms, turning donor differences into apparent acquired resistance or transdifferentiation before errors propagate into published literature, derived resources and machine-learning pipelines.

## Results

### Misidentification pervades sequencing modalities and has tripled over a decade

linegate streams roughly one million read pairs from a public run over HTTP byte ranges, aligns them and tallies alleles at common autosomal single-nucleotide polymorphisms (SNPs)^37–39^ genotyped in the claimed cell line alone^13^ (Fig. 1a and Methods). First, an identity log-likelihood ratio (LLR) compares observed reads under the claimed line’s genotypes, accommodating strong allelic imbalance at heterozygotes, against an unrelated donor drawn from 1000 Genomes allele frequencies. Fixed thresholds of LLR ≥ +20 for a match and ≤ −20 for a mismatch at ≥500 covered sites cleanly separated all 142 known-identity runs from 417 deliberate swaps across 65 donor groups (Supplementary Table 1). Second, linegate estimates the foreign read fraction *f* by maximum likelihood exclusively at strictly homozygous sites of the claimed line^40,41^, independently of the identity call so that minor admixture inside matching runs remains detectable. Because copy-number variation, loss of heterozygosity and subline drift^42^ do not introduce non-claimed alleles across thousands of homozygous sites simultaneously, *f* distinguishes authentic cultures (*f* ≈ 0), mixtures (0.10 ≤ *f* < 0.90) and complete replacements (*f* ≥ 0.90) without requiring any contaminant genome.

**Fig. 1.**
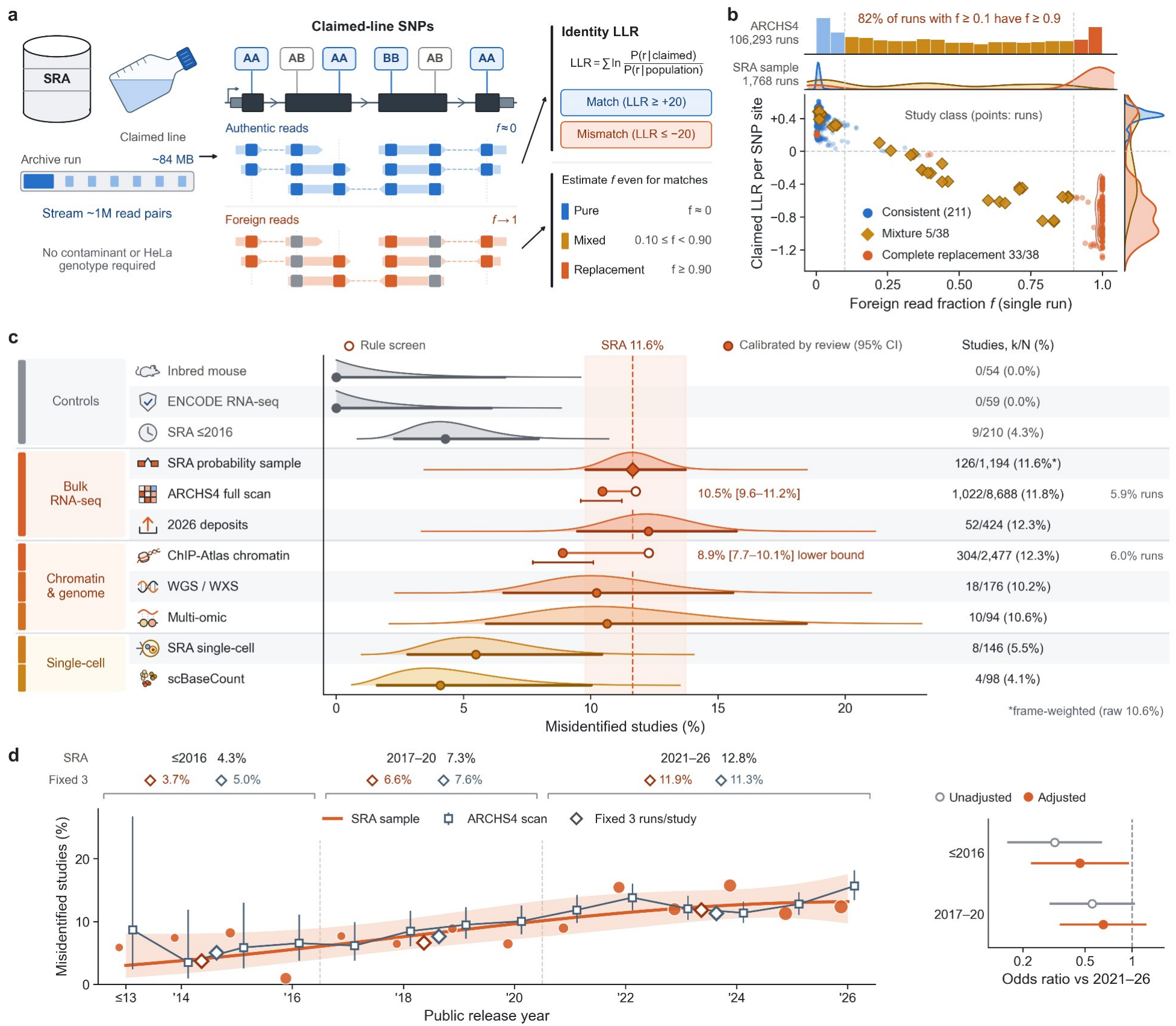
Cell line misidentification across sequencing archives and release years. **a**, Single-reference verification workflow in linegate. An opening read slice (∼84 MB, ∼1M read pairs) is scored solely against the claimed line’s autosomal SNP genotype to compute an identity log-likelihood ratio (LLR; ≥500 covered sites) against a population null and an independent foreign read fraction (*f*) at strictly homozygous sites. **b**, Run-level phase space of *f* versus per-site LLR across 1,768 SRA runs (249 studies; 33/38 misidentified studies are complete replacements at *f* ≥ 0.90 and 5/38 are mixtures), topped by the *f* distribution across 106,293 ARCHS4 runs (81.9% of runs with *f* ≥ 0.10 sit at *f* ≥ 0.90). **c**, Study-level misidentification prevalence across 11 cohorts and negative controls, showing rule-based screens (open circles), stratified manual confirmation estimates (filled circles; ARCHS4 10.5% [95% CI 9.6–11.2%], ChIP-Atlas 8.9% [7.7–10.1%] strict lower bound) and run-level rejection rates (grey). The vertical dashed line and shaded band denote the frame-weighted SRA estimate (11.6%, 95% CI 9.8–13.7%). Error bars show 95% Wilson intervals or weighted Jeffreys posteriors. **d**, Annual misidentification rates by public release year in SRA (circles scaled by study count; quadratic logistic fit with 95% CI) and ARCHS4 (squares with 95% Wilson intervals; years through 2013 pooled). Open diamonds give exact expected rates when sampling three definite runs per study without replacement. Right, unadjusted and multivariable-adjusted Firth odds ratios (with 95% Wald CIs) for SRA release eras relative to 2021–2026.

To measure archive-wide prevalence without selection bias, we built a sampling frame of human cell line RNA-sequencing (RNA-seq) studies mapping to 66 core reference lines from the November 2026 SRA snapshot (subsequently confirmed across more than 1,000 lines in ARCHS4 and a 2026 census; Methods and Supplementary Table 8). Auditing a stratified probability sample of 1,194 assessable studies with manual metadata review of every flagged study revealed that 11.6% of studies (weighted to the frame, 95% confidence interval [CI] 9.8–13.7%; 126 confirmed studies) sequenced cells other than the labelled line (Fig. 1c). Most errors were complete replacements rather than low-level mixtures: across a 249-study subsample (1,768 runs), authentic runs had a median *f* of 0.008, whereas 33 of 38 misidentified studies (87%) were complete replacements (*f* ≥ 0.90) and only 5 were mixtures (Fig. 1b). An archive-wide scan of 106,293 ARCHS4 runs with estimable *f* confirmed the same bimodal pattern, with 81.9% (5,864 of 7,158) of runs at *f* ≥ 0.10 sitting at *f* ≥ 0.90 (Fig. 1b, top). Streaming only the opening slice closely matched full-file genotyping: scoring ten evenly spaced windows across 603 runs agreed in 592 of 593 callable runs, the lone exception being a concatenated four-library chimera (Extended Data Fig. 1a and Supplementary Table 2).

Negative controls and multi-modality cohorts confirmed that this ∼10–12% prevalence reflects contemporary bulk practice rather than false positives (Fig. 1c). The same pipeline found 0 whole-strain swaps across 54 inbred mouse RNA-seq studies scored against 52 Mouse Genomes Project strains^43,44^ (Supplementary Table 4), 0 misidentified series among 59 ENCODE human cell line series released since 2021^45^, and 4.3% (9 of 210) in SRA studies released through 2016, consistent with earlier audits^25^. In contrast, a full scan of ARCHS4^2^, run independently at a second site with a 1,021-line RNA-seq reference covering all 878 lines represented in ARCHS4, rejected 5.9% of called samples (6,740 of 114,782) spanning 1,022 of 8,688 series with ≥3 called runs (11.8% rule-level; 10.5%, 95% CI 9.6–11.2%, after stratified manual confirmation at 88.9% across 167 sampled series). A prospective census of studies newly released between August and November 2026 confirmed 52 of 424 (12.3%, 95% CI 9.5–15.7%). Chromatin and genomic assays converged on the same range: scanning 19,087 libraries in ChIP-Atlas^5^ rejected 6.0% of called runs (1,000 of 16,704) across ATAC-seq, DNase-seq and ChIP-seq, flagging 304 of 2,477 non-consortium BioProjects (12.3% rule-level; 10.5% strong mismatches; 8.9%, 95% CI 7.7–10.1%, strict manual-confirmation lower bound across 163 stratified BioProjects). Whole-genome and whole-exome sequencing (WGS/WXS) yielded 18 of 176 misidentified studies (10.2%: 5 of 90 WGS and 13 of 86 WXS), and multi-omic studies assaying RNA alongside chromatin or DNA yielded 10 of 94 (10.6%). Single-cell studies showed lower but substantial bench misidentification: 5.5% (8 of 146; 0 of 9 pooled CRISPR screens) in SRA and 4.1% (4 of 98; 3.2% purely in vitro) in scBaseCount^7^.

Over the past decade, misidentification nearly tripled in the SRA probability sample and climbed in parallel across ARCHS4 (Fig. 1d). Grouped by public release year, confirmed SRA rates rose from 4.3% (9 of 210) through 2016 to 7.3% (12 of 164) in 2017–2020 and 12.8% (105 of 820) in 2021–2026, while ARCHS4 series rose from 6.0% (21 of 348) to 9.1% (164 of 1,812) and 12.8% (837 of 6,528; library-level 2.4% to 4.2% to 6.4%). Holding sampling opportunity constant at exactly three definite runs per study without replacement preserved the full gradient in both SRA (3.7% to 6.6% to 11.9%; institution-clustered bootstrap 95% CI 1.5–6.2% versus 9.6–14.3%) and ARCHS4 (5.0% to 7.6% to 11.3%; Fig. 1d). In a Firth penalized logistic regression^46^ adjusting for submitter region, GEO linkage, publication status, study size and cell line popularity, studies released through 2016 had less than half the odds of misidentification of 2021–2026 studies (adjusted odds ratio [OR] 0.46, 95% CI 0.23–0.94; OR 0.44, 95% CI 0.22–0.90, after also adjusting for four-tier experimental design; Extended Data Fig. 1d). The surge remained robust after cohort deduplication, common-line direct standardization and non-linear surge decomposition, with complete-culture replacements accounting for 83% of the ARCHS4 increase (Extended Data Fig. 1b–d and Supplementary Table 3). Rates rose across prolific (10–49 series: 14.4%) and low-volume submitters alike, climbed across North America (4.8% to 9.1%), Europe (0.0% to 8.3%), unparsed-region submissions (6.1% to 10.1%) and other regions (0.0% to 16.4%) while staying elevated in East Asia (18.1% to 20.5% from 2017–2020 to 2021–2026), and rose 2.6- to 3.6-fold even inside non-selective acute and baseline studies (Extended Data Fig. 1b–d).

### Selection in the incubator amplifies minor contaminants and biases perturbed arms

Why are archival errors predominantly complete replacements, and why do they frequently strike the exact experimental arm carrying a study’s biological claim? We integrated read-resolved donor identities across ARCHS4 with Cellosaurus growth traits^16^, dual-donor allele decomposition, blinded arm annotations and anonymized institutional histories to trace how physical culture boundaries and experimental selection shape replacements (Fig. 2a).

**Fig. 2.**
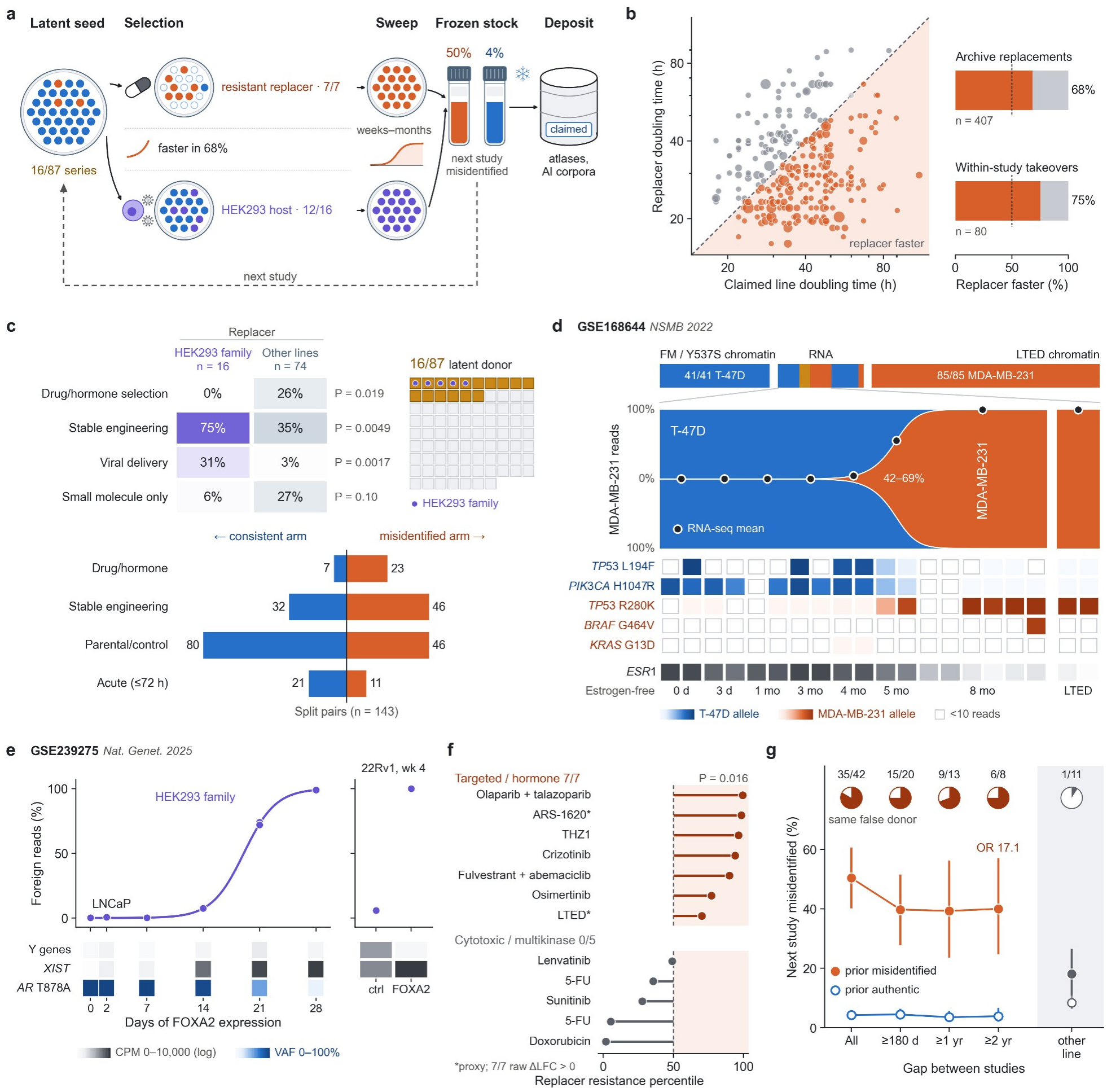
Experimental selection and institutional persistence of cell line replacements. **a**, Proposed model linking minor parental contaminants to selection-driven sweeps under drug/hormone treatment or lentiviral engineering and multi-year institutional recurrence. **b**, Cellosaurus median doubling times for 408 non-HeLa, non-HEK293 ARCHS4 replacements (277/407 faster, two-sided Wilcoxon *P* = 3.7 × 10^−11^; right bars compare archive replacements with 80 within-study one-way takeovers). **c**, Split-swap arm features by substituting donor (HEK293 family, *n* = 16, versus other named lines, *n* = 74; two-sided Fisher’s exact tests), minor-donor detection in consistent arms (16/87 series), and paired arm enrichment across all 143 split-swap pairs (bottom). **d**, Longitudinal T-47D→MDA-MB-231 replacement during long-term oestrogen deprivation (LTED) in GSE168644 (158 libraries across four assays): run identity calls (top), MDA-MB-231 RNA-seq read fraction (continuous-time logistic rate *s* = 0.107 d^−1^ across dated runs; undated LTED separate), and driver variant allele fractions (VAFs; open squares: depth <10) with *ESR1* expression (CPM). **e**, HEK293-family takeover during lentiviral *FOXA2* expression in LNCaP (18 runs, days 0–28; logistic *R*^2^ = 0.9999, *s* = 0.501 d^−1^) and 22Rv1 (week 4) in GSE239275, alongside mean Y-gene expression, *XIST* and pooled *AR* T878A VAF. **f**, Pre-existing PRISM resistance percentiles across 12 drug- or hormone-selection split swaps grouped post hoc by mechanism (7/7 targeted/hormone cases positive in raw ΔLFC, two-sided binomial *P* = 0.016, versus 0/5 cytotoxic/multi-kinase cases; asterisks mark proxies). **g**, Misidentification probability in consecutive same-institution ARCHS4 studies of the same line (*n* = 1,702 pairs, 777 institutions; 95% bootstrap/Wilson CIs) across minimum gaps, with same-donor recurrence pies and a ≥1-year different-line comparator.

Replacements first obey culture-niche barriers and basal growth competition. Across 487 resolved non-HeLa replacements in ARCHS4, 482 (99.0%) stayed strictly within adherent-to-adherent or suspension-to-suspension culture; this segregation held at 110 of 111 (99.1%) inside 360 dual-modality institutions that deposited both culture types, where 0 of 219 adherent replacements came from a suspension line (6 of 96 suspension replacements versus 1 of 559 adherent replacements crossed modalities overall; Fisher’s exact *P* = 5.3 × 10^−5^). Routine medium aspiration removes floating contaminants from adherent flasks while adherent invaders attach to suspension vessels, ruling out random post-culture tube swaps as the dominant driver of archive-wide misidentification. Within each niche, faster-dividing cells win (Fig. 2b): excluding the HeLa-like block and HEK293 family, replacers had a shorter Cellosaurus doubling time than claimed lines in 277 of 407 non-tied events (68.1%, median 29.5 h versus 36.3 h; two-sided Wilcoxon *P* = 3.7 × 10^−11^), exceeding a usage-weighted same-modality null (58.1%, Monte Carlo *P* = 0.0004) and reaching 75.0% (60 of 80, *P* = 3.1 × 10^−5^) in one-way takeovers within multi-line studies. Under typical doubling-time differences, exponential competition sweeps from *f* = 0.10 to *f* = 0.90 in roughly two to four weeks, explaining the scarcity of sampled intermediate mixtures (Extended Data Fig. 2a–c).

Experimental perturbations impose directional selection that amplifies latent contaminants specifically in treated arms (Fig. 2c). When we decomposed minor donor alleles across 87 split-swap series (studies in which one arm matched the claimed line and another was replaced), we detected the *same* substituting donor at low abundance (≥1% lower bound; median 9.8%) inside read-consistent arms of 16 series (17 line pairs, 63 runs; 0 of 1,387 runs positive across five unrelated control donors per run; Supplementary Table 3). Blinded arm annotation across all 143 confirmed split-swap line pairs (138 ARCHS4 series) showed strong enrichment of the replaced arm for prolonged drug or hormone selection (23 versus 7 pairs, two-sided binomial *P* = 0.0052; 67 versus 33 combining drug/hormone selection and stable engineering, *P* = 8.7 × 10^−4^), whereas parental or untreated controls (46 versus 80, *P* = 0.0031) and acute treatments ≤72 h (11 versus 21, *P* = 0.11) leaned towards the consistent arm (Fig. 2c; cf. historical single-line reports^47,48^).

To distinguish between replacement routes, we stratified split swaps by substituting donor identity (Fig. 2c, top). Replacements by the HEK293 family (*n* = 16; HEK293, HEK293T and HEK293-FT derive from one donor and share a SNP genotype) concentrated in stable genetic-engineering arms (12 of 16, 75%, versus 26 of 74, 35%, for other named cancer lines; Fisher’s exact *P* = 0.0049) and in series explicitly documenting viral vector delivery (5 of 16, 31%, versus 2 of 74, 3%; *P* = 0.0017), yet never occurred in drug- or hormone-selection arms (0 of 16 versus 19 of 74, 26%; *P* = 0.019). This specificity matches viable HEK293-family packaging cells carrying antibiotic-resistance and transgene plasmids entering transduced cultures and outgrowing target cells under selection (Extended Data Fig. 2d). Archive-wide denominators across all 8,688 ARCHS4 series confirmed both pathways prospectively: prolonged drug or hormone selection carried a 6.5% incidence of confirmed split swaps versus 1.0% in acute perturbations (cell-line-stratified Mantel–Haenszel OR = 5.70, *P* = 3.0 × 10^−7^), while across 7,876 non-HEK293-claimed series stable engineering selectively elevated HEK293-family takeover (1.00% versus 0.39%; Mantel–Haenszel OR = 3.35, *P* = 0.00058; 5.24 in CRISPR or knockout studies) without altering HeLa-like takeover (1.69% versus 1.72%, *P* = 0.95; formal donor-by-design interaction ratio of odds ratios = 2.64, Wald *P* = 0.012; Extended Data Fig. 1d).

Longitudinal multi-time-point series capture both donor transitions directly. In GSE168644^49^ (158 runs across four assays), oestrogen-receptor-positive (ER^+^) T-47D breast cancer cells underwent long-term oestrogen deprivation (LTED) after parental STR verification alone (Fig. 2d). Full-medium and 3-day to 3-month LTED RNA-seq runs matched pure T-47D (*f* ≤ 0.5%), ER^−^ triple-negative MDA-MB-231 alleles emerged at month 4 (5.0–6.8%), reached 42–69% at month 5 and exceeded 99% across all 8-month and undated long-term LTED runs (continuous-time logistic rate *s* = 0.107 per day). Across pooled 8-month runs, T-47D drivers disappeared (*TP53* L194F, 0 of 50 reads; *PIK3CA* H1047R, 0 of 57) as *ESR1* fell, while native MDA-MB-231 mutations appeared (*TP53* R280K, 67 of 68; *BRAF* G464V, 28 of 36; *KRAS* G13D, 14 of 24), variants reported in Fig. 1h and Extended Data Fig. 1i of ref.^49^ as acquired mutations. All 126 chromatin libraries split identically: 41 of 41 full-medium and *ESR1*-Y537S libraries were pure T-47D, whereas 85 of 85 LTED ATAC-seq, CUT&RUN and ChIP-seq libraries were pure MDA-MB-231; notably, in the authentic *ESR1*-Y537S model (Extended Data Fig. 7f of ref.^49^), the reported dissociation of CoREST from ERα/FOXA1 sites did not occur. An independent WXS study that reported full STR authentication (PRJNA604231^50^) showed authentic MCF-7 arms alongside T-47D LTED matching co-cultured ZR-75-1, paralleling covalent-inhibitor resistance sweeps in GSE164326^51^ and PRJNA1451306 (Extended Data Fig. 3a,c,d and Supplementary Table 6).

A parallel sweep occurred during lentiviral engineering in GSE239275^52^, where male prostate lines LNCaP and 22Rv1 were transduced with HEK293T-packaged *FOXA2* to model neuroendocrine transdifferentiation (Fig. 2e). Across 18 LNCaP RNA-seq runs over 28 days, HEK293-family reads followed a logistic trajectory (*R*^2^ = 0.9999, *s* = 0.501 per day) from 0.25% on days 0–7 to 7.4% (day 14), 72.7% (day 21) and 99.0% (day 28). Female-specific *XIST* rose from ≤6.8 to 7,494–8,380 counts per million (CPM) while LNCaP-specific *AR* T878A fell from 208 of 208 reads to 1 of 6, and in companion 22Rv1 cultures Y-chromosome transcripts fell >200-fold (323–354 to 1.6 CPM) as *XIST* climbed to ∼9,000 CPM, coinciding with the embryonic-kidney neural signature interpreted in Fig. 2b,c of ref.^52^ as prostate transdifferentiation. Across 12 evaluable drug- or hormone-selection split swaps queried in PRISM^53^ (Fig. 2f and Supplementary Table 3), the substituting line was pre-existing resistant to the selecting agent in 7 of 7 targeted-therapy or hormone-deprivation swaps (median compound percentile 94.0, two-sided binomial *P* = 0.016; all 7 raw viability differences ΔLFC strictly positive, +0.23 to +2.15, directionally concordant in GDSC2^54^ and DepMap Chronos^55^), compared with 0 of 5 broad cytotoxic or multi-kinase swaps (all 5 raw ΔLFC < 0; Fisher’s exact *P* = 0.0013).

Once a replaced culture enters a laboratory’s freezer, errors recur across years (Fig. 2g). Across 1,702 consecutive ARCHS4 study pairs of the same claimed line from 777 anonymized institutions (sharing zero accessions), a prior misidentified study raised misidentification in the institution’s next study of that line from 4.3% (67 of 1,557) to 50.3% (73 of 145; cell-line-stratified Mantel–Haenszel OR = 8.58, *P* = 9.1 × 10^−22^), with 35 of 42 donor-resolved repeat errors (83%) carrying the exact same false donor. Across gaps ≥2 years (median 3.5 years), recurrence stayed at 40.0% versus 3.9% (OR = 17.1, *P* = 8.1 × 10^−6^; 6 of 8 same donor), exceeding institutions switching to a different cell line (18.1% versus 8.4%; same donor 1 of 11).

### Existing safeguards fail, and errors propagate into conclusions, gene-set libraries and epigenome atlases

None of the community’s three safeguards intercepted these replacements before deposition or corrected them afterwards (Fig. 3a). First, problem-line registries catch only tainted names, not clean names attached to wrong cells: across the entire SRA frame, only 27 studies deposited directly under a registered problem-line name (set aside prior to random sampling), whereas 11.6% of studies depositing under clean names such as Hep G2, MCF-7 or LNCaP sequenced another line, and 21 of 31 read-resolved replacers were themselves registered contaminants. Even direct use of registered problem names goes unblocked: in the 2026 SRA intake alone, 14 registered contaminated lines were deposited under their own names across 13 studies (65 runs). Second, in a blinded audit of 92 open-access articles, STR authentication statements appeared equally often in misidentified (9 of 26, 35%) and authentic (21 of 66, 32%; Fisher’s exact *P* = 0.81) studies across journal tiers, consistent with testing parental stocks rather than post-selection or post-transduction arms. Third, post-publication correction was virtually absent: misidentified ARCHS4 series in our strict core tier linked to at least 525 articles with 22,731 citations (upper bound 630 articles and 28,236 citations across all 1,022 flagged series, at 65% linkage recall; including 11 core-tier papers in *Cell*, *Nature* or *Science* with citation rates equal to clean series), yet yielded only 1 retraction (GSE128405^56^, whose notice did not mention cell identity), 1 expression of concern and no identity-related correction notice we could locate (Fig. 3a). In 18 of 25 manually read articles from the subsample, the text described the wrong cell line throughout.

**Fig. 3.**
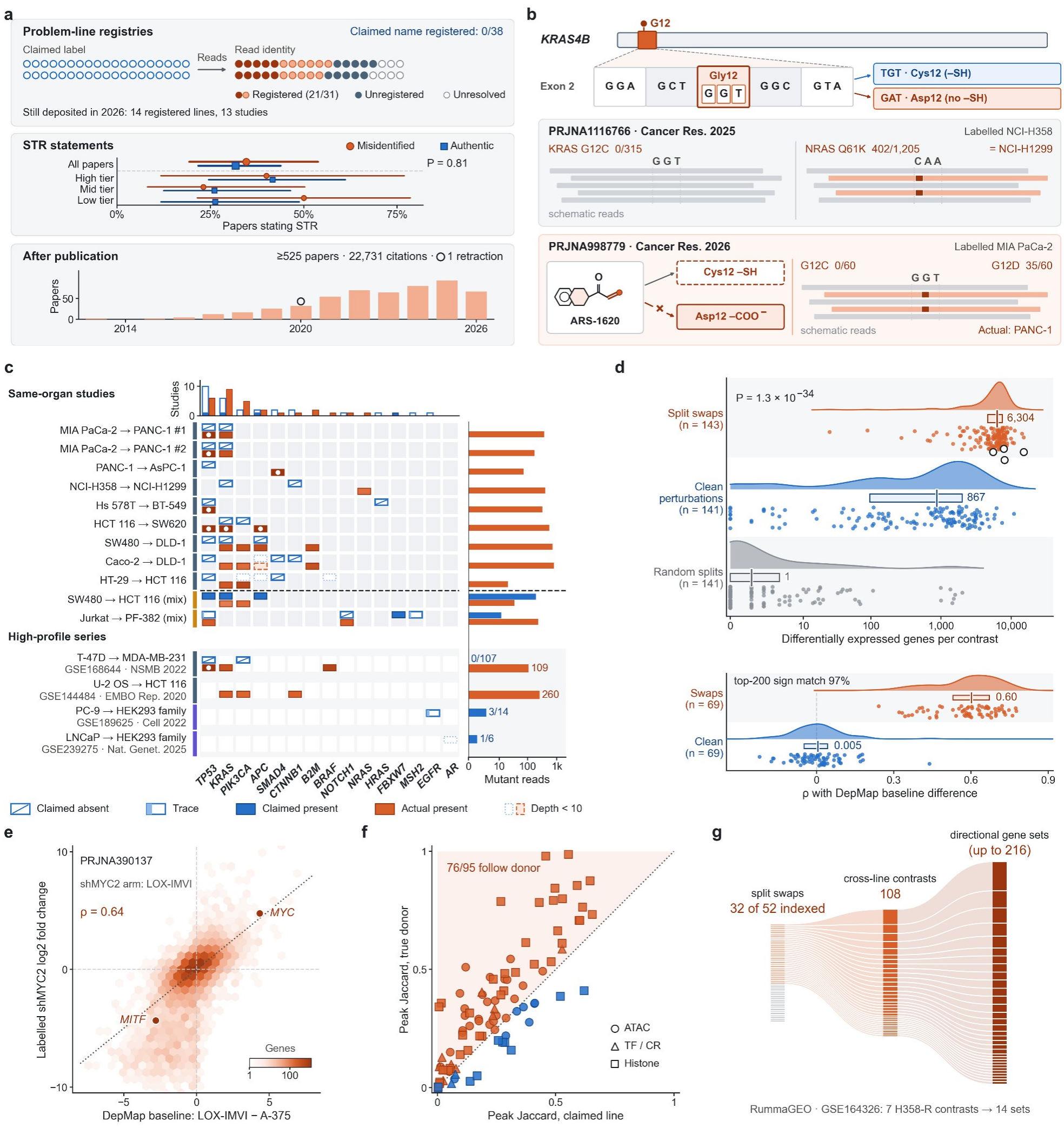
Failed safeguards and downstream impact on published contrasts, gene sets and epigenome peaks. **a**, Community safeguards: registry status of read-resolved donors in the 253-study subsample (21/31 listed by ICLAC/Cellosaurus; 14 registered lines still deposited in 2026); blinded STR reporting across 92 open-access papers (9/26 misidentified versus 21/66 authentic, two-sided Fisher’s exact *P* = 0.81; 95% Wilson CIs); and publication years of ≥525 core-tier papers linked to misidentified ARCHS4 series (22,731 citations; 1 unrelated retraction). **b**, *KRAS* codon 12 read support in two *Cancer Research* G12C studies: NCI-H358 runs in PRJNA1116766 carried 0/315 G12C and 402/1,205 *NRAS* Q61K (NCI-H1299); ARS-1620-treated MIA PaCa-2 runs in PRJNA998779 (GSE239297 RNA-seq) carried 0/60 G12C and 35/60 G12D (PANC-1). **c**, Claimed versus actual driver support across 11 same-organ swaps and four spotlight series (bars: summed mutant reads; dashed outlines: depth <10; GSE189625 *EGFR* E746_A750del fell from 1,027/1,241 to 3/14 reads, or 621 to 4.5 per 10M human Q30 reads). **d**, Differentially expressed genes (PyDESeq2, FDR <0.05, |log_2_FC| >1) across 143 split swaps (median 6,304), 141 clean perturbations (867) and 141 random splits (1; two-sided Mann–Whitney *P* = 1.3 × 10^−34^ and 5.4 × 10^−48^; boxes: median and IQR), plus DepMap baseline correlation across 69 non-HeLa swaps (median ρ = 0.60, top-200 directional agreement 97%) versus controls (0.005). **e**, Labelled shMYC2 log_2_ fold changes in PRJNA390137 versus DepMap LOX-IMVI minus A-375 baseline differences (11,928 genes, ρ = 0.64). **f**, Strict leave-one-BioProject-out ChIP-Atlas peak Jaccard overlap against cross-study donor versus claimed-line references (76/95 experiments favour the donor, two-sided binomial *P* = 3.0 × 10^−9^; 47/61 BioProjects). **g**, Propagation of 52 RummaGEO v2.5-indexed split swaps into 108 pure cross-line contrasts and up to 216 directional gene sets (14 in GSE164326).

Two *Cancer Research* studies of mutant *KRAS* illustrate how unrecognized swaps remove the molecular target of an experiment (Fig. 3b and Supplementary Table 6). In PRJNA1116766^57^, which modelled *KRAS*(G12C) lung cancer using NCI-H358 alongside wild-type NCI-H1299 (*NRAS* Q61K) and reported STR profiling, 0 of 315 reads at *KRAS* codon 12 in NCI-H358 runs carried G12C (all were wild-type GGT) while 402 of 1,205 reads at *NRAS* codon 61 carried Q61K, matching NCI-H1299. In PRJNA998779 (GSE239297 RNA-seq)^58^, which treated claimed MIA PaCa-2 cells (*KRAS* G12C) with the Cys12-covalent inhibitor ARS-1620, 0 of 60 human reads spanning codon 12 encoded Cys12; instead, 35 of 60 encoded *KRAS* G12D and 140 of 140 carried the *TP53* R273H allele of PANC-1 alongside 75–85% unannotated mouse reads. Across all 11 same-organ misidentified studies with sufficient depth, claimed-line driver mutations had zero supporting reads in all 9 complete replacements while replacer drivers predominated (Fig. 3c). Split-swap case studies showed the same driver loss: in GSE144484^59^ (Fig. 4A–C of that study), all 6 *MLLT6*-knockout U-2 OS runs matched HCT 116, gaining 260 of 602 mutant reads across *KRAS* G13D, *PIK3CA* H1047R and *CTNNB1* S45del (versus 0 of 609 in wild-type U-2 OS); in GSE189625^60^, while the *BAX/BAK/BOK* triple-knockout arm (Fig. 2D–I) was authentic PC-9, all 8 siBAX/BAK runs (Fig. 7L–N) matched the HEK293 family, with *EGFR* exon-19 deletion reads dropping from 1,027 of 1,241 (620.8 per 10 million human Q30 reads) to 3 of 14 (4.5 per 10 million; 137-fold lower per run) alongside a 0.4–14% HEK293 gradient across all 12 companion siCtrl and siATF4 runs (Extended Data Fig. 3b). Across every spotlighted study, hallmark mutations or expression signatures of the substituting donor directly matched the results reported in the published figures (Supplementary Table 6), ruling out post-experimental file-upload mix-ups.

**Fig. 4.**
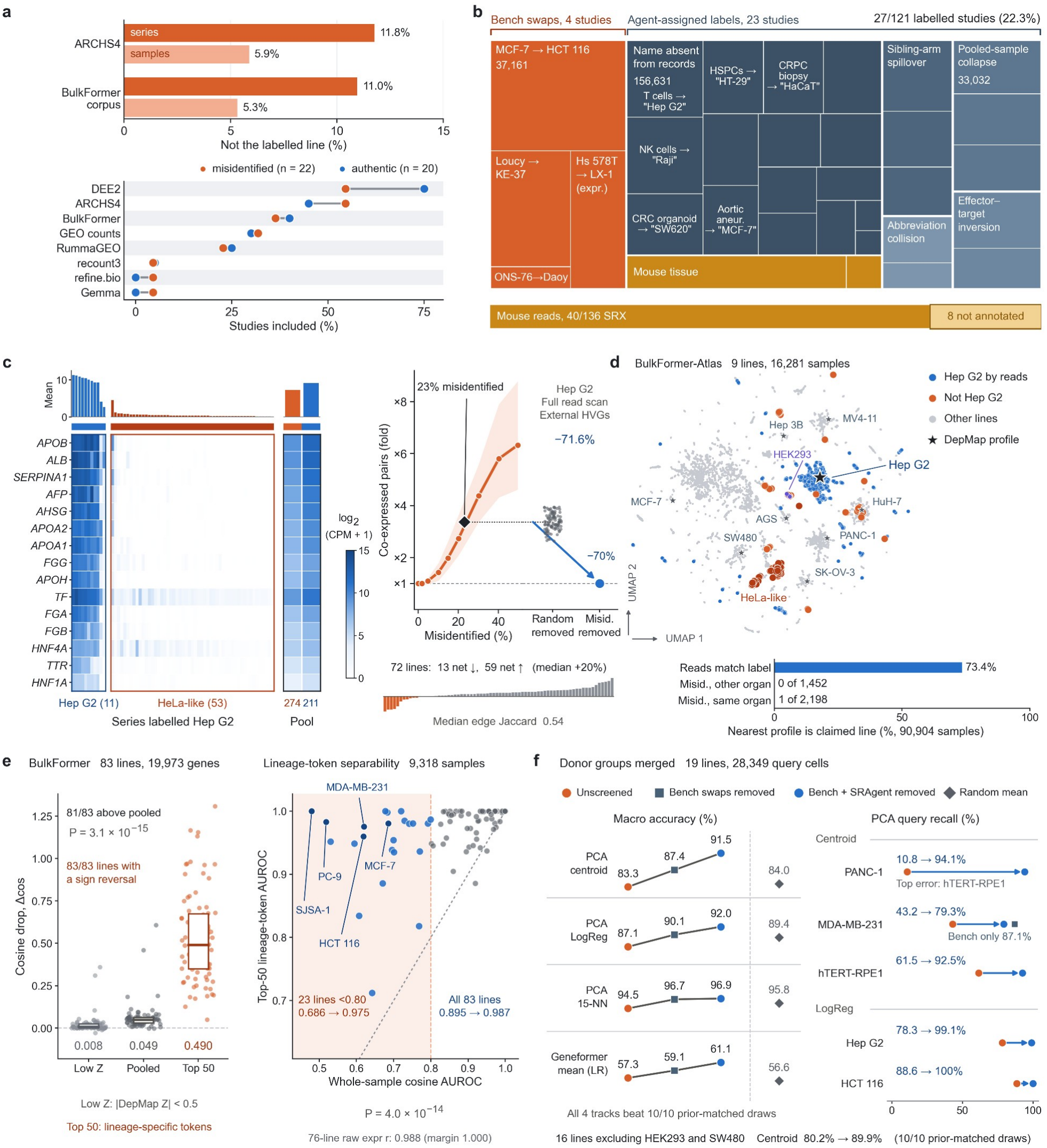
Mislabelled corpora, foundation-model representations and single-cell reference mapping. **a**, Sample- and series-level misidentification in ARCHS4 and the BulkFormer PreBULK corpus (top), and redistribution of 22 misidentified versus 20 authentic studies across eight secondary resources (bottom). **b**, Treemap of cell counts in affected scBaseCount libraries across 27 of 121 mislabelled studies (22.3%): 4 bench swaps (83,519 cells; F9/LX-1 by expression similarity) and 23 SRAgent annotation errors (254,189 cells, including 2 pure mouse libraries and primary patient biopsies labelled as cancer lines). Bottom bar: 40 of 136 xenograft/co-culture libraries with ≥5% mouse reads (8 unannotated). **c**, Expression of 15 hepatocyte markers in verified versus HeLa-like Hep G2 series (left), co-expression network inflation during titration of misidentified series (centre; 30-draw mean and 95% interval; 100 random removals in grey; −70% on cleaning), and net strong-pair change across all 72 read-audited lines on 2,000 external DepMap variable genes (bottom right; 13 net decreases including Hep G2 −71.6%, 59 increases, median edge Jaccard 0.54). **d**, BulkFormer-Atlas UMAP of 16,281 samples and 9 DepMap prototypes (stars), with nearest-prototype match rates across 90,904 read-called samples (2,504 unresolved mismatches omitted from bars). **e**, Contextual token shifts (Δcos across 19,973 genes, 83 lines, 9,451 samples) comparing low-specificity background tokens (|DepMap *Z*| < 0.5), pooled embeddings and each line’s top 50 lineage tokens (left; median 0.008, 0.049 and 0.490; two-sided paired Wilcoxon *P* = 3.1 × 10^−15^), and per-line AUROC separating mislabelled from authentic samples across 9,318 eligible samples (right; 0.895 to 0.987 overall, 0.686 to 0.975 for 23 lines <0.80; *P* = 4.0 × 10^−14^). **f**, Two-layer scBaseCount reference cleaning across 28,349 query cells (19 lines, donor-group merged) in four classifiers compared with 10 class-prior-matched random subsamples (diamonds; full cleaning beats 10/10 draws in every track), with five cross-donor rescue examples (right).

Within-study split swaps generate massive differential-expression artefacts dominated by donor identity (Fig. 3d–g and Supplementary Table 5). Across all 143 confirmed ARCHS4 split-swap pairs (138 series), contrasting consistent against misidentified arms yielded a median of 6,304 differentially expressed genes (interquartile range [IQR] 4,643–7,448; reaching 15,141 in GSE189625^60^ and 6,595 in GSE288840^61^, whose doxorubicin-resistant arm sequenced OVCAR-8 [NCI/ADR-RES]^48^ beside authentic MCF-7), over sevenfold above 141 matched clean perturbations (median 867; Mann–Whitney *P* = 1.3 × 10^−34^) and 141 random splits (median 1; *P* = 5.4 × 10^−48^; Fig. 3d). Across 69 non-HeLa pairs with both lines in DepMap, labelled log_2_ fold changes closely tracked baseline DepMap expression differences between the substituting and claimed lines (median Spearman ρ = 0.60 versus 0.005 in clean controls, *P* = 6.3 × 10^−24^; median 97.0% directional agreement across the top 200 genes; 68 of 69 pairs at empirical *P* ≤ 0.01). In PRJNA390137^62^, for example, the second *MYC* hairpin sequenced LOX-IMVI while the first remained A-375 (ρ = 0.64), placing *MYC* 27-fold higher after knockdown; in GSE164326^51^, ARS-1620-resistant H358-R matched NCI-H1299 with 6,043 differentially expressed genes (ρ = 0.73, 200 of 200 top gene directions matching DepMap; Fig. 3e and Extended Data Fig. 3a). Automated mining transfers these contrasts directly into public gene-set libraries: RummaGEO v2.5^6^ indexes 371 of 1,022 misidentified ARCHS4 series (36.3%), with 32 indexed split swaps forming 108 pure cross-line condition pairs (up to 216 directional gene sets, including 14 sets in GSE164326; Fig. 3g). Epigenome atlases shift in parallel: under strict leave-one-BioProject-out evaluation across 95 misidentified ChIP-Atlas experiments^5^ (61 independent BioProjects, generic epitope tags excluded), MACS2 GRCh38 peak Jaccard overlap favoured cross-study references of the true donor over the claimed line in 76 of 95 experiments (80.0%, two-sided binomial *P* = 3.0 × 10^−9^; ATAC-seq 29 of 36, transcription factors and chromatin regulators 10 of 13, histone marks 37 of 46) and 47 of 61 BioProjects (77.0%, *P* = 2.7 × 10^−5^; Fig. 3f).

Across 529 confirmed bulk events (511 BioProjects), reference-free clustering grouped 1,241 unreferenced human runs into 103 donor blocks (99.96% within-block concordance; Extended Data Fig. 4 and Supplementary Table 6). A single block resembling HeLa by expression (585 runs, 160 BioProjects under 27 line names, also matching 11 rejected runs in the SRA single-cell partition in 110 of 110 comparisons) and the HEK293 family (175 runs, 50 BioProjects under 26 cancer line names) together absorbed ∼30% of bulk errors. Cross-assay genotyping across 36 misidentified multi-omic studies separated 14 upstream stock replacements from 15 single-assay swaps; in our random multi-omic cohort, 7 of 10 misidentified studies carried a substituted chromatin library beside authentic RNA-seq of the same cells, an error invisible to expression-only screening.

### Mislabelled corpora and metadata agents distort biological AI pipelines

Among verifiable samples with a referenced cell line label and definite read call, 5.9% in ARCHS4 (6,740 of 114,782; 11.8% of series) and 5.3% in the BulkFormer PreBULK pretraining corpus^10^ (4,438 of 83,374; 11.0% of series) were not the labelled line, and eight secondary repositories redistributed misidentified and authentic studies at similar rates (Fig. 4a).

In scBaseCount^7^, an LLM-agent-curated repository of >300 million human single-cell profiles supporting virtual-cell models^8^, automated metadata annotation introduced a second, far larger layer of error on top of wet-laboratory swaps (Fig. 4b). After excluding five studies claiming OVCAR-5 (whose CCLE SNP6 profile matches HOP-92), biological bench swaps accounted for 4 of 98 cell line studies (4.1%; 7 libraries, 83,519 cells, including 37,161 HCT 116 cells labelled MCF-7 in PRJNA885781 and 22,895 KE-37 cells labelled Loucy in PRJNA708347). In a further 23 studies (28 libraries, 254,189 cells), the cell line label itself was introduced by scBaseCount’s LLM agent (SRAgent) and contradicted the sequenced material (Fig. 4b; cf. ref.^29^). Comparing agent outputs against raw NCBI/GEO records resolved five failure modes: assigning cell line names absent from all primary records (18 libraries, 156,631 cells), including labelling two pure C57BL/6 mouse ovary and lung datasets (>99.9% mouse reads, 21,319 cells) and human primary biopsies (male-infertility T cells, aortic aneurysm, metastatic prostate cancer, colorectal organoids, cord-blood NK cells and differentiated HSPCs) as cancer lines such as Hep G2, MCF-7, SW620 and HaCaT; collapsing deliberate multi-line pools into one name (PRJNA634136, labelled PC-9; 3 libraries, 33,032 cells); spilling a sibling arm’s line name onto patient tumours or xenografts (3 libraries, 30,515 cells); inverting CAR-T effectors with SK-BR-3 targets (2 libraries, 21,306 cells); and colliding clinical codes such as ‘MM6’ and ‘BM1’ with Mono-Mac-6 and KP-N-RT-BM-1 (2 libraries, 12,705 cells). Combined, 27 of 121 evaluable cell-line-labelled studies (22.3%, 337,708 cells; 25 of 119, or 21.0%, excluding mouse tissues; 0 of 5 among mega-atlases >20 libraries) carried wrong cell line labels. In addition, species screening across 136 human-partition libraries from xenograft or co-culture projects detected ≥5% mouse reads in 40 libraries (282,983 cells), 8 of which (57,163 cells) carried no mouse or xenograft annotation anywhere (Extended Data Fig. 5d).

Unscreened labels distort pooled profiles and systematically reorder co-expression networks (Fig. 4c and Supplementary Table 5). Across all 29 ARCHS4 lines with ≥3 confirmed misidentified series, lineage markers were depressed before cleaning; in Hep G2 (63 of 274 series misidentified, 53 HeLa-like), removing misidentified series raised the 15-gene hepatocyte mean from 7.3 to 9.2 log_2_(CPM + 1) and cut strong gene pairs (|*r*| > 0.60 across 2,005 genes) by 70%, from 240,835 to 71,444 (random removal: 241,558), with titration pools tracking the unscreened archive (3.4-fold inflation at 23.0% misidentified; Fig. 4c). Across all 72 lines with ≥25 read-called series and ≥3 rejected series on an independent 2,000-gene DepMap panel, Hep G2 dropped identically (−71.6%, 73,553 to 20,859), whereas overall strong pairs fell in 13 lines and rose in 59 (median +20.4%) with median edge-set Jaccard overlap of only 0.54 (Fig. 4c, bottom right), showing that heavy single-donor contamination manufactures spurious correlations while heterogeneous admixture dilutes true within-line covariance.

We next asked whether pretraining on a corpus containing 5–6% mislabelled samples corrupts the internal representations of a self-supervised transcriptome foundation model (Fig. 4d,e). Across all 90,904 read-called ARCHS4 samples embedded with BulkFormer-Atlas^10^, 73.4% of authentic samples (62,207 of 84,750) ranked their claimed DepMap prototype first, compared with 0 of 1,452 cross-organ, HeLa-like or HEK293 replacements and 1 of 2,198 (0.05%) same-organ replacements (>98% of resolved swaps lay closer to their true donor; Fig. 4d). Yet because BulkFormer compresses pooled vectors into a narrow anisotropic cone, absolute cosine similarity to the claimed prototype stays high (0.85–0.95) even for mislabelled runs. Probing all 19,973 vocabulary genes in frozen BulkFormer-Latest across 83 high-exposure lines (9,451 samples) resolved this discrepancy (Fig. 4e): low-specificity background tokens (|DepMap *Z*| < 0.5) barely shifted (median Δcos 0.008), anchoring pooled cosines near the claimed prototype (0.049), whereas each line’s top 50 DepMap-specific lineage tokens dropped by a median of 0.490 (81 of 83 lines above pooled, two-sided Wilcoxon *P* = 3.1 × 10^−15^), crossing below zero in all 83 lines (median 17 of 50 tokens). Scoring 9,318 eligible samples by the mean cosine of their top 50 lineage tokens separated mislabelled from authentic profiles at a median AUROC of 0.987 versus 0.895 for pooled embeddings (*P* = 4.0 × 10^−14^; lifting the 23 lines with pooled AUROC < 0.80 from 0.686 to 0.975; Fig. 4e, right). Across 7,423 matched samples from 76 lines, top-50 contextual tokens (median AUROC 0.985) matched single-prototype 500-gene expression correlation (*r*_claim_, 0.988, *P* = 0.94), whereas the simple 500-gene expression margin (*r*_claim_ − *r*_best other_) reached 1.000 directly from counts without GPU inference (Extended Data Fig. 5e). Thus self-supervised masked-gene pretraining does not corrupt donor identity inside lineage tokens; rather, errors enter biological AI workflows at the first step that aggregates, conditions on or transfers metadata labels, while read-free screening is best handled by lightweight expression margins.

Single-cell reference mapping demonstrated that downstream label transfer directly (Fig. 4f and Extended Data Fig. 5a–c,f). In PRJNA885781, 37,161 cells labelled MCF-7 lacked luminal markers (*ESR1* 0.33% versus 80.1%; *TFF1* 0.00% versus 75.0%) and expressed colorectal *CDX2* (10.8% versus 0.10%), matching HCT 116 reads. Mapping 1,500 authentic HCT 116 query cells (PRJNA781454) onto a 16-line scBaseCount reference containing five bench swaps misclassified 84.8% as MCF-7 under HVG + PCA and 95.6–99.1% under frozen Geneformer-V2-104M logistic regression^63^; removing those five linegate-rejected libraries restored HCT 116 recall from 15.1% to 99.5% in PCA and from 0.07% to 47.2–51.9% under Geneformer-V2 logistic regression (Extended Data Fig. 5b,c). Expanding to 28,349 BioProject-disjoint query cells across 19 lines in a 113-library scBaseCount corpus (60 clean, 7 bench-swap and 27 SRAgent-error reference libraries; crediting same-donor sister pairs HEK293T/HEK293-FT and SW480/SW620), stepwise removal of bench swaps and SRAgent errors monotonically improved donor-adjusted macro accuracy across every classifier tested, including PCA nearest centroid (83.3% to 87.4% to 91.5%), PCA logistic regression (87.1% to 90.1% to 92.0%), 15-nearest neighbours (94.5% to 96.7% to 96.9%) and frozen Geneformer-V2 mean-pooled logistic regression (57.3% to 59.1% to 61.1%), beating all 10 class-prior-matched random subsamples in every model (Fig. 4f and Supplementary Table 5). Excluding the three sister-line queries confirmed strong cross-donor gains (PCA centroid 80.2% to 89.9%), exemplified by PANC-1 (10.8% to 94.1%), MDA-MB-231 (43.2% to 79.3%), hTERT-RPE1 (61.5% to 92.5%), Hep G2 (78.3% to 99.1%) and HCT 116 (88.6% to 100%; Fig. 4f and Extended Data Fig. 5f).

### An open-world single-reference gate for archives and actionable catalogues

To enable routine identity gating at submission or before downstream reuse, we expanded linegate to 1,055 human cell lines across 996 biological donors on both GRCh37 and GRCh38 (989 identity-verified CCLE SNP arrays, 54 CCLE RNA-seq profiles and 13 multi-study consensus profiles of widely used non-CCLE lines such as HEK293, HEK293T, HEK293-FT, HaCaT, hTERT-RPE1, MCF-10A and IMR-90; Fig. 5a and Methods). This panel covers 72.3% (665 of 920) of human cell line RNA-seq studies deposited in 2026, up from 47.3% (435 of 920) for the 66-line core panel, and can reach 80.5–85.2% by adding consensus profiles for the top 20–50 historical non-CCLE lines (Extended Data Fig. 6d). Across held-out runs, linegate accepted 137 of 137 callable true labels (median LLR +6,957, including 62 of 62 consensus-line runs independent of threshold calibration) and 0 of 414 wrong labels (median best wrong label −3,882; Fig. 5a), gave identical calls on GRCh37 and GRCh38, flagged mouse reads from the first 25,000 spots, and produced 0 false accepts across 146,045 same-ancestry label swaps scored with 1000 Genomes superpopulation allele frequencies (Extended Data Fig. 6c and Supplementary Table 1).

**Fig. 5.**
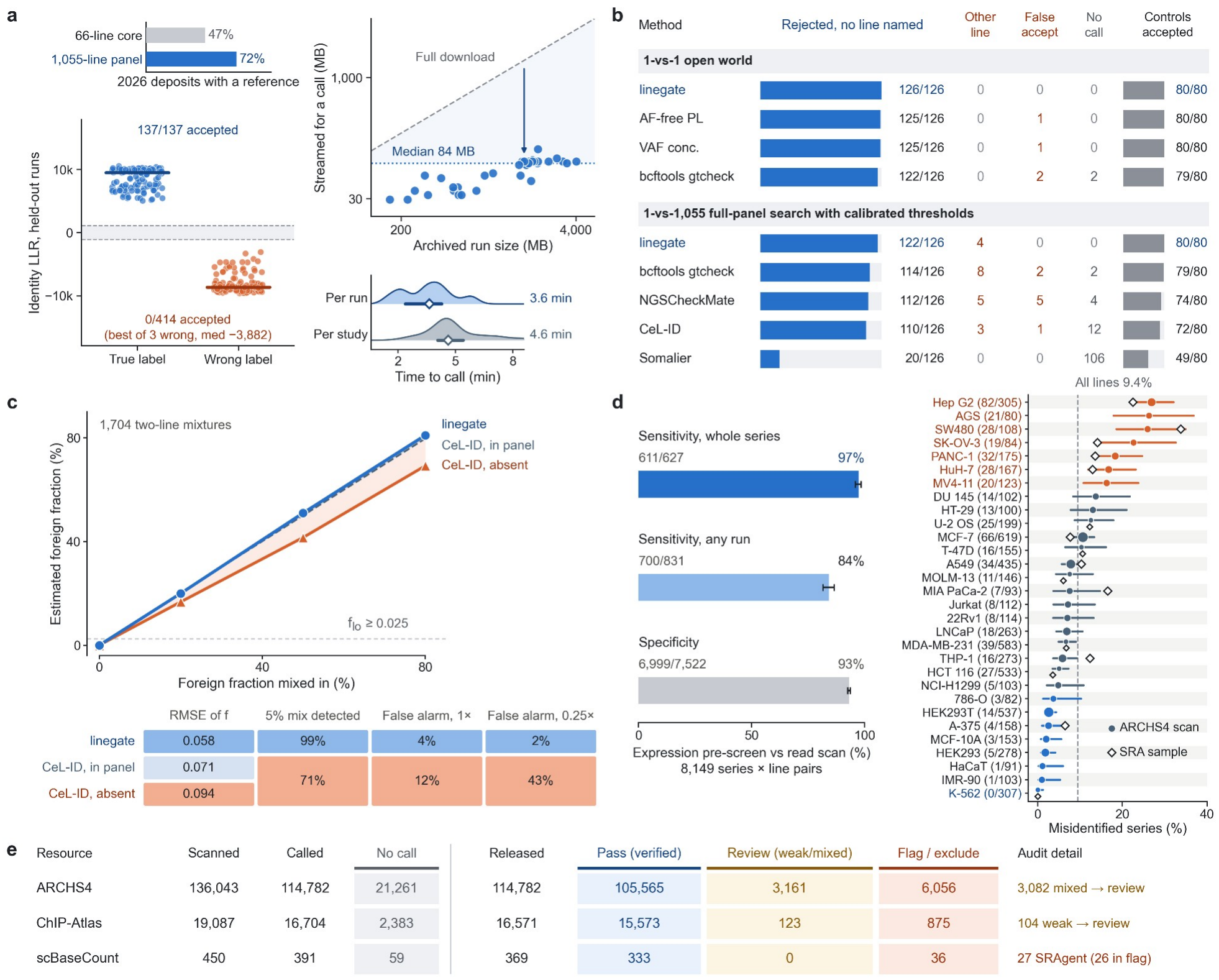
Single-reference verification with linegate and sample-level triage across three archives. **a**, Coverage of 920 human cell line RNA-seq studies deposited in 2026 by the 66-line core (47%) and 1,055-line panel (72%), held-out LLR separation (137/137 callable true labels accepted, median +6,957; 0/414 wrong labels accepted, median best −3,882; shaded band −20 to +20), streamed download volume versus archived size across 40 runs (median 84 MB), and runtime distributions per run (median 3.6 min) and per 2026 census study (4.6 min; *n* = 432). **b**, Open-world 1-vs-1 testing (top) versus thresholded 1-vs-1,055 panel search (bottom) across 126 mislabelled archive runs and 80 authentic controls, comparing linegate against AF-free Phred likelihood, VAF concordance, bcftools gtcheck, NGSCheckMate, CeL-ID and Somalier. **c**, Foreign read fraction (*f*) accuracy across 1,704 two-line mixtures (0–80%, 1× and 0.25× depth) comparing linegate against CeL-ID with contaminants present or withheld from the panel (horizontal line: detection criterion *f*_lo_ ≥ 0.025; bottom matrix summarizes RMSE, 5% detection and pure-run false alarms). **d**, DepMap 500-gene expression pre-screen sensitivity and specificity across 8,149 ARCHS4 series–line pairs (left), and per-line misidentification rates across the 30 most studied lines in ARCHS4 (circles, 95% Wilson intervals; dashed line 9.4% across 12,803 pairs) versus SRA (diamonds, lines with ≥15 pairs). **e**, Triage breakdown of 131,722 released verification calls across ARCHS4 (114,782), ChIP-Atlas (16,571) and scBaseCount (369) into verified passes, review flags and high-confidence exclusions.

Verification is fast enough for repository ingest and resilient to genomic evolution, narrow-peak chromatin libraries and base editing. Across 40 public runs, linegate finished in a median of 3.6 minutes while streaming 84 megabytes (one-twentieth of the archive file, independent of total run size), and three-run 2026 census studies took a median of 4.6 minutes and 264 megabytes (Fig. 5a). On the 27 laboratory-evolved MCF-7 strains of Ben-David et al.^42^, linegate accepted 27 of 27 ultra-low-pass WGS runs (minimum LLR +1,020.5; 0 false mixtures), 22 of 22 callable targeted-panel runs and 18 of 18 single-cell runs with 0 false accepts across 288 breast-cancer swaps, and preserved clean separation across 26,049 high-MSI and highly aneuploid ARCHS4 runs. Because its 6.86-million-SNP site set spans intergenic and intronic regions, linegate called 299 of 299 narrow-peak transcription-factor ChIP-seq runs at 500,000 spots (median 6,116 sites) and recovered 14 of 14 site-sparse chromatin runs at one million spots (Extended Data Fig. 6c). Metabolic nascent-RNA labelling and base editing likewise caused no unwarned false rejections: linegate accepted 17 of 17 CRISPR base-editor series (323 of 323 runs), 18 of 19 4sU/SLAM-seq/TT-seq series (238 of 239 runs, 99.6%) and 22 of 22 unswapped ADAR/HyperTRIBE series, found 0% transition-skew artefacts across 521 SRA and 1,909 archived rejected runs, tolerated up to 30% synthetic per-base U-to-C or A-to-I conversion without false rejection, and intercepted all 53 of 53 extreme 40% cytosine base-editor rejections via six-channel strand-folded transition asymmetry (0.0% unwarned false rejection; AUROC = 1.000 against 510 confirmed swaps; Extended Data Fig. 6b).

Because open-world 1-vs-1 testing scores only the claimed genotype, it never assigns an unlisted human donor, HeLa-like culture or mouse library to an innocent panel line. We benchmarked linegate against bcftools gtcheck^39^, NGSCheckMate^30^, CeL-ID^31^ and Somalier^34^ using the same 1,055-line panel across 126 misidentified archive runs and 80 authentic controls (Fig. 5b and Supplementary Table 1). In same-task 1-vs-1 testing, linegate rejected 126 of 126 mislabelled runs and accepted 80 of 80 controls without naming any alternative line, outperforming allele-frequency-free Phred likelihood and dosage concordance (125 of 126 each) and 1-vs-1 bcftools gtcheck (122 of 126, 79 of 80 controls). In thresholded 1-vs-1,055 panel search, linegate rejected 122 of 126 without naming a panel line (0 false accepts, 80 of 80 controls) versus 114, 112, 110 and 20 for gtcheck, NGSCheckMate, CeL-ID and Somalier (controls 79, 74, 72 and 49 of 80); the remaining four runs matched by linegate were genuine in-panel donors missed by exonic pre-filtering (Supplementary Table 1). To evaluate strictly guaranteed out-of-panel inputs, we masked each run’s entire true donor group across 137 known-identity runs: linegate cleanly rejected 137 of 137 in both 1-vs-1 and panel-search modes with 0 innocent lines named (versus 1 for AF-free PL, 6 for dosage concordance and 137 for forced best matching; Extended Data Fig. 6a). Component ablations confirmed that each design choice addresses a distinct failure mode (Extended Data Fig. 6a): 1-vs-1 testing eliminates false panel assignments, the 6.86-million-SNP site set boosts chromatin callability at ≥500 sites from 0.75% to 98.6% over the 26,248-site coding union (74.5-fold higher median coverage: 5,887 versus 79 sites), and the 60:20:20 Hardy–Weinberg LLR prevents the 12.3–26.3% outright false rejections of diploid 50:50 models on extreme loss-of-heterozygosity and targeted-panel tumours while eliminating swap false accepts. Estimating *f* from claimed-line homozygotes alone was invariant to contaminant presence in the panel: across 1,704 two-line mixtures, linegate achieved an RMSE of 0.058 in both settings, detected 99% (141 of 142) of 5% mixtures and kept pure-run false alarms to 2–4%, whereas CeL-ID top-*K* regression degraded when contaminants were absent (RMSE 0.071 to 0.094, underestimating 80% replacements by 11 percentage points, with 12–43% pure-run false alarms; Fig. 5c).

For legacy expression matrices lacking raw reads, the 500-gene DepMap expression margin^12^ provides a fast pre-screen, flagging 97% (611 of 627) of whole-series replacements and 84% (700 of 831) of pairs with any rejected run at 93% specificity across 8,149 ARCHS4 series–line pairs, though reads remain essential for mixtures, chromatin swaps and non-DepMap lines (Fig. 5d). Vulnerability across 12,803 ARCHS4 series–line units (9.4% overall; ρ = 0.82–0.96 with SRA) spanned two orders of magnitude, from 26.9% in Hep G2 (82 of 305) down to 0% in K-562 (0 of 307; Fig. 5d). To enable immediate curation across bulk, epigenomic and single-cell resources, we release sample-level verification catalogues covering 131,722 called libraries across ARCHS4 (114,782), ChIP-Atlas (16,571) and scBaseCount (369) in Supplementary Table 7 (Fig. 5e), separating verified passes (105,565, 15,573 and 333) from review flags (3,161 ARCHS4 mixtures or weak calls and 123 ChIP-Atlas weak mismatches or reference issues) and high-confidence exclusions (6,056 ARCHS4, 875 ChIP-Atlas and 36 scBaseCount alongside 27 SRAgent label flags).

## Discussion

Roughly one in nine contemporary human cell line sequencing studies in public archives sequenced cells other than the labelled line, five- to tenfold above the 1–2% discordance measured in curated pharmacogenomic panels and consortia^22–24,26,27^. Consortium benchmarks accurately describe the collections they cover (our pipeline likewise finds zero misidentified series in ENCODE RNA-seq), but they do not capture ordinary repository traffic, where misidentification nearly tripled over the past decade even when holding the number of checked runs per study constant.

Viewing cell culture through experimental selection explains both why archival errors appear overwhelmingly as complete replacements and why they strike the experimental arm carrying a study’s central biological claim. Contaminating lines divide faster than displaced cells, obey adherent and suspension niche barriers and can sit undetected inside control arms before selection begins. Months of drug or hormone deprivation select pre-existing resistant contaminants, replacing T-47D with MDA-MB-231 or NCI-H358 with *KRAS*-wild-type NCI-H1299, whereas lentiviral engineering selectively enriches the HEK293 packaging-host family (interaction *P* = 0.012). At the same time, rising rates inside non-selective acute and baseline studies show that experimental selection explains *which arm* and *which donor* win rather than alone driving the entire decade-long rise. Longitudinal institutional data point to two compounding forces behind that broader climb: among 571 parent institutions active both before and after 2020 in ARCHS4, misidentification rose from 8.5% to 12.2% (consistent with a frozen-stock ratchet as replaced stocks are cryopreserved and shared while routine STR checks stay limited to newly purchased parental vials), while 1,917 newly entering institutions in 2021–2026 debuted even higher at 13.4% as RNA-seq diffused into non-specialist laboratories. For experimentalists, the practical lesson is clear: the more dramatic a resistance, transdifferentiation or long-term selection phenotype appears, the more critical it is to authenticate every endpoint arm and every assay library rather than relying on a parental STR certificate.

As public sequencing archives increasingly feed automated aggregators and machine-learning models, unrecognized swaps compound at every reuse step. Mislabelled runs reorder co-expression networks, inject cross-line signatures into RummaGEO^6^ and shift ChIP-Atlas peak tracks^5^, while LLM metadata agents such as SRAgent in scBaseCount^7,29^ introduce a still larger post-archiving error layer by assigning cancer line names to patient biopsies and mouse tissues. Our foundation-model analyses draw a crisp boundary for biological AI: self-supervised masked-gene pretraining does not read metadata labels, so BulkFormer retains donor identity at the lineage-gene token level even while pooled similarity stays compressed; degradation enters whenever pipelines aggregate, condition on or transfer metadata labels, as seen in single-cell reference mapping.

Sequencing reads already carry a donor fingerprint across thousands of common polymorphisms, and verifying it is inexpensive. Because linegate scores only the claimed genotype from ∼84 megabytes of streamed reads, it avoids full downloads, prevents false assignment of unlisted donors or mouse libraries to innocent panel lines, tolerates subline evolution^42^ and base editing, and operates uniformly across bulk RNA, single-cell RNA, chromatin and genome assays. Two inherent boundaries make our prevalence estimates conservative: reference availability (72% of 2026 studies covered, expandable to ∼85% via consensus profiles, leaving unreferenced HeLa and multi-donor pools such as HUVEC-C unassessed) and donor-group resolution. Because single-donor SNP genotyping cannot distinguish isogenic derivatives or same-donor sister lines (such as HEK293T versus HEK293-FT, SW480 versus SW620, or paired wild-type and knockout clones), automated ingest badges should be labelled ‘Donor-Verified’ rather than implying subline or edit verification, which still requires targeted mutation or vector checks. Because curation agents can introduce fresh label errors after primary submission, identity gating belongs at two checkpoints: at repository ingest, where SRA, ENA^1^ and GEO already run taxonomic *k*-mer screens and can attach graded ‘Donor-Verified’, ‘Admixture Warning’, ‘Review’ or ‘Mismatch’ badges with immediate submitter alerts (Supplementary Table 1); and at pre-reuse curation, where our 131,722 sample-level verification calls and lightweight expression margins allow atlases and AI pipelines to screen out mislabelled libraries before training or publishing derived signatures.

## Methods

### Study eligibility and data governance

All analyses used public, open-access sequencing runs and metadata from established cell lines in NCBI SRA, EMBL-EBI ENA, DDBJ and GEO. Primary cohorts and released lookup catalogues were restricted to established non-infected human cell line models, excluding primary tissue, organoids, deliberate co-cultures, xenografts, controlled-access datasets and infectious-disease or microbial-challenge experiments (external compendia such as ARCHS4, ChIP-Atlas and scBaseCount were scanned as distributed and filtered against these eligibility criteria in released tables and downstream analyses). Consistent with the NIH HeLa Genome Data Use Agreement restricting redistribution of HeLa germline genotypes, linegate neither builds, loads nor distributes a HeLa (CVCL_0030) or registered HeLa-derivative genotype reference; studies claiming HeLa were left unassessed and excluded from primary denominators, while linegate’s open-world single-reference design detects HeLa contamination in any non-HeLa culture by rejecting the claimed line’s genotype, and controlled-access repositories can load an authorized HeLa profile on-premise without algorithmic changes. Unreferenced runs in block 1 are described as ‘resembling HeLa by expression’ solely from reference-free donor-block clustering paired with DepMap expression similarity. Submitter organizations were mapped in memory via salted HMAC-SHA256 digests to anonymous identifiers after coarse geographic region assignment and are never named. Full-text STR authentication reporting was audited across 92 open-access articles linked to the subsample (NCBI PubMed Central XML or publisher open-access editions).

### Sampling frames and multi-modality cohorts

Sampling frames were built from the 16 November 2026 NCBI SRA metadata snapshot (43,487,713 public runs; Supplementary Table 8). Eligible main-frame runs were public *Homo sapiens* short-read RNA-seq runs hosted by NCBI with ≥200 Mb of sequence and mean spot length ≥50 bp whose cell line annotation mapped unambiguously to a single Cellosaurus entry (release 57.0)^16^. Eligible BioProjects required ≥4 runs across ≥2 BioSamples (16,663 studies), of which 7,783 claimed one of 179 lines mapped to the 66-line RNA-seq core reference panel. Setting aside 27 studies claiming registered problem lines and removing 55 primary, co-culture or xenograft studies yielded a frozen frame of 7,701 studies (246 released ≤2016 and 7,455 in 2017–2026). Studies were traversed in a fixed pseudo-random order, sampling the ≤2016 stratum near-exhaustively and up to eight runs per study; 1,194 studies had ≥3 definite calls and were assessable (short-seed realignment of runs ≤55 bp yielded identical confirmed findings; Supplementary Table 2).

Additional cohorts followed the same eligibility rules (Supplementary Table 8): 59 ENCODE cell line RNA-seq series released from 2021 (132 runs)^45^; 54 inbred mouse RNA-seq studies scored against 1,968,858 SNPs distinguishing 52 Mouse Genomes Project strains and C57BL/6J^43,44^ (Supplementary Table 4); a prospective census of all eligible studies first released between 1 August and 24 November 2026 (434 studies, 424 assessable, 52 confirmed; up to three runs per study); a random multi-omic cohort of 94 assessable studies assaying RNA (≥2 runs) alongside chromatin or DNA (≥2 runs) in the same claimed line; and an SRA single-cell cohort of 146 assessable studies (2018–2026, ≥2 definite runs per study after removing xenografts, barnyard mixtures, multi-line pools, feature-barcode libraries and misclassified bulk studies). For WGS and WXS, 175 sampled BioProjects (604 SRX) and 31 assessable BioProjects from an initial 40-study genome sample claiming array-referenced lines were audited under five symmetric exclusion rules applied identically to consistent and rejected studies (removing non-DNA libraries, single-cell or whole-genome-amplified DNA, matched normal B-lymphoblastoid lines, the ambiguous homonym EBC1/NB-EbC1, exosome DNA and Retain-seq PRJNA1333946), leaving 176 assessable bulk nuclear WGS/WXS BioProjects (90 WGS and 86 WXS; 6 additional submitter metadata errors tallied separately; Supplementary Table 7 sheet d2 and Supplementary Table 8).

### Streaming, alignment, identity LLR and foreign read fraction

linegate streams the first 1,000,000 spots of paired-end RNA-seq runs (2,000,000 single-end; 500,000 spots for chromatin runs; 200 evenly spaced windows of 2,500 spots for WGS/WXS) over HTTP byte ranges via a local range-caching proxy to SRA Toolkit (v3.4.1). Before extraction, linegate inspects archive headers (vdb-dump or sra-stat) to detect coordinate-sorted aligned cSRA files and automatically switches them to 10 evenly spaced windows spanning 0–100% of total spots so genomic coverage stays uniform without full downloads. Reads ≥30 nt are aligned with minimap2 (v2.31)^38^; main archived RNA-seq scans used default spliced seeds (-ax splice:sr, *k* = 21, *w* = 11), with all runs ≤55 bp also validated using short seeds (-ax splice:sr -k 14 -w 5, default in linegate v0.2.0; Supplementary Table 2), and short-read genomic presets (-ax sr -k 14 -w 5) used for ultra-short (≤40 bp) DNA and chromatin runs. Primary alignments (mapping quality ≥ 20) are piled up with samtools and bcftools (v1.25)^39^ across 6,864,699 autosomal biallelic SNPs (1000 Genomes Phase 3 allele frequency 0.05–0.95 on GRCh37, with 6,825,755 one-to-one lifted GRCh38 sites)^37^. Single-cell runs automatically trim barcode/poly(T) mates, and 50,000 human-specific versus 50,000 mouse-specific 25-mers from 2,000 orthologous transcripts estimate mouse read share from the first 25,000 spots.

For identity scoring at each covered site *i* with reference and alternate read counts (*r_i_, a_i_*) and total depth *d_i_* = *r_i_* + *a_i_ ≥* 1, counts are proportionally scaled to cap effective depth at *D* = 10 via *s_i_* = *min*(1 *, D* / *d_i_*), giving 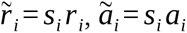 and 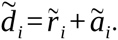 With per-base error *ε* = 0.01 and an imbalance-tolerant heterozygote mixture accommodating tumour allele-specific expression and aneuploidy, genotype likelihoods up to a common binomial factor are

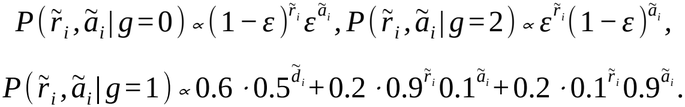

Against an unrelated donor drawn under Hardy–Weinberg equilibrium from 1000 Genomes global alternate-allele frequency *p_i_* with genotype weights 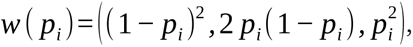 the site and total log-likelihood ratios for claimed genotype 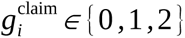 are

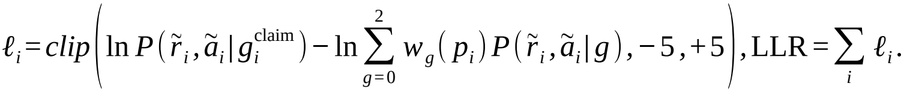

Runs with ≥500 scored sites are called a match at LLR ≥ +20 and a mismatch at LLR ≤ −20 (mismatches with per-site LLR > −0.20 are flagged as weak for manual review).

The foreign read fraction *f ∈* [0, 1] is estimated solely at strictly homozygous sites of the claimed line (reference depth ≥10, minor-allele reads ≤1%, recurrently noisy sites masked; ≥1,000 covered homozygous sites required, so 16 sparse panel profiles with <1,000 genotyped sites support identity LLR but not *f*)^40,41^. At each covered site *i*, depth is hypergeometrically thinned to *n_i_ ≤* 20 with *k_i_* reads carrying the non-claimed (foreign) allele whose population frequency is 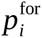 Integrating over an unrelated contaminant donor’s foreign-allele dosage *h∈* {0, 0.1, 0.5, 0.9, 1 } with Hardy–Weinberg allelic-imbalance weights 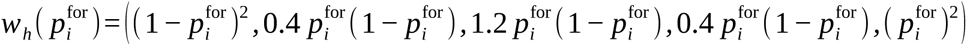 gives the per-site likelihood

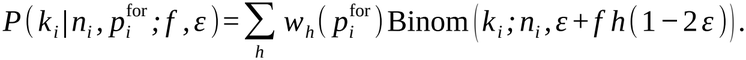

Both *f* and the run-specific error rate *ε ∈* [3 *×* 10*^−^* ^5^, 0.05] are fitted by profile maximum likelihood on a discrete grid, with 95% confidence bounds (*f* _lo_ *, f* _hi_) obtained from 300 multinomial block-bootstrap draws over 10-Mb genomic windows. Admixture is detected when *f* _lo_ *≥* 0.025, classed as complete replacement at 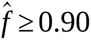 and mixture at *f* _hi_ < 0.90; in our operational 2D policy (Supplementary Table 1 sheet k), a match carrying detected admixture routes to an admixture-warning pass tier rather than an unqualified Donor-Verified badge. Because RNA-seq read abundance scales with cellular mRNA yield, *f* estimates a fraction of reads rather than cells; consequently, logistic selection rates *s* fitted to RNA-seq trajectories in GSE168644 and GSE239275 reflect effective transcript-weighted takeover rates and may shift slightly relative to cell-count ratios if quiescent and proliferating lines differ in total mRNA per cell.

### Reference panels, calibration and robustness stress tests

Thresholds were calibrated on 142 known-identity runs and 417 non-HeLa label swaps across 65 donor groups on the 66-line CCLE RNA-seq core panel^13^ and locked prior to auditing (Supplementary Table 1). The 1,055-line pan-assay reference panel contains 1,056 entries across 996 biological donors (grouped at opposite-homozygote rate ≤0.03; EFO-27 represented by both array and RNA-seq entries): 989 identity-verified CCLE SNP6 array profiles^11,24^, 54 CCLE RNA-seq profiles and 13 multi-study consensus profiles built from 6–9 independent authentic BioProjects each (HaCaT, HEK293, HEK293T, HEK293-FT, Flp-In T-REx 293, hTERT-RPE1, MCF-10A, IMR-90, GM12878, HCCLM3, LX-2, LNCaP and PC-9). Held-out validation spanned 138 runs (137 callable, including 62 callable consensus-line runs independent of threshold calibration, of which 61 were also BioProject-disjoint from calibration) and 414 wrong labels, 6 dual-assembly runs and 58 DNA calibration runs. Robustness tests evaluated: (1) 138 non-HeLa runs from Ben-David et al.^42^ (PRJNA398960 ULP-WGS and OncoPanel targeted sequencing; GSE114462 10x scRNA-seq) plus 288 breast-cancer swaps; (2) 5,728 high-MSI and 20,321 highly aneuploid consistent ARCHS4 runs; (3) 146,045 same-ancestry label-swap evaluations (138,178 unique run–donor pairs) and 207 real same-ancestry misidentified runs rescored with 1000 Genomes AFR, EAS and EUR allele frequencies across 1,025 ancestry-annotated panel lines; and (4) chromatin callability across 885 DNA/chromatin runs (including 299 narrow-peak transcription-factor ChIP-seq runs) and 500k/1M/2M spot recovery on 14 site-sparse chromatin runs.

### Archive-wide read scans of ARCHS4, ChIP-Atlas and scBaseCount

The complete ARCHS4 (v2.7)^2^ and BulkFormer PreBULK^10^ scan streamed 136,043 eligible runs at an independent site against a frozen 1,021-line RNA-seq reference covering all 878 lines represented in ARCHS4 (994 donor groups; 8,427 of 8,428 shared calls agreed with the primary site), yielding 114,782 definite calls (108,042 consistent, 6,740 rejected across 9,373 series; 8,688 series had ≥3 called runs, 1,022 with ≥1 rejected run across 598 whole-series replacements, 153 multi-line whole-line replacements, 132 additional confirmed split-swap series and 139 partial mismatches; grey-zone accounting in Supplementary Table 7). For ChIP-Atlas^5^, up to 8 chromatin SRX per BioProject × claimed line (with full-project sampling in select multi-assay series) were streamed (19,087 SRX; 16,704 definite calls: 15,704 consistent, 1,000 rejected, or 6.0%, across 2,487 callable BioProjects, after reproducing 108 of 108 DNA calibration calls at *r* = 0.996). Removing 7 consortium-flagged projects and 3 rejected solely on RNA-unverified OCI-Ly10 or DOV13 array profiles yielded 304 of 2,477 BioProjects (12.3%; 260 of 2,477, 10.5%, strong mismatches at per-site LLR ≤ −0.20), spanning ATAC-seq (7.5%), DNase-seq (8.0%), transcription-factor/chromatin-regulator ChIP-seq (6.2%), input controls (5.6%) and histone ChIP-seq (4.6%; spike-in controls 1 of 180). For scBaseCount (12 January 2026 *Homo sapiens* partition, 35,263 SRX, 302.3M cells)^7^, all cell-line-labelled BioProjects mapping to panel references were audited (450 valid-reference SRX after excluding 10 OVCAR-5 libraries matching HOP-92 at 96.8%; 391 definite calls: 356 consistent, 35 rejected across 119 valid-reference BioProjects), supplemented by competitive human–mouse alignment across low-mapping libraries and 136 xenograft/co-culture libraries, and manual audit of all 124 callable and 9 zero-callable BioProjects against raw NCBI/GEO records (4 of 98 bench swaps; 23 studies / 28 libraries of SRAgent errors; combined 27 of 121). Released catalogues in Supplementary Table 7 (114,782 ARCHS4, 18,951 ChIP-Atlas [16,571 called] and 437 scBaseCount [369 valid-reference called] rows, totalling 131,722 released calls versus 131,877 archive-scanned calls; full reconciliation in Supplementary Table 7 sheet 0) record algorithm calls, reference validity, audited status and graded triage actions while omitting unverified and HeLa-derivative best-match candidates. Stratified manual confirmation against the SRA rubric evaluated fixed-seed samples of flagged ARCHS4 series (*n* = 167: 119 strong, 48 weak-only) and non-consortium ChIP-Atlas BioProjects (*n* = 163: 121 strong, 42 weak-only), giving weighted confirmation rates of 88.9% in ARCHS4 (92.4% strong, 27.1% weak-only; calibrated prevalence 10.5%, 95% CI 9.6–11.2%) and 72.4% in ChIP-Atlas (82.6% strong, 11.9% weak-only; strict lower bound 8.9%, 95% CI 7.7–10.1%).

### Culture ecology, selective sweeps, drug resistance and institutional persistence

Growth patterns (adherent, suspension, mixed) and median doubling times were parsed from Cellosaurus 57.0^16^ (cross-checking DepMap annotations against ATCC/DSMZ for nine misannotated haematopoietic suspension lines) across 908 lines. Modality segregation used Fisher’s exact test and 10,000 marginal-preserving permutations; paired doubling-time differences (*Δ* DT = DT_replacer_ *−* DT_claimed_) used two-sided Wilcoxon tests and 5,000 usage-weighted same-modality Monte Carlo draws; per-line risk across 121 lines (≥15 ARCHS4 series) used quasi-binomial regression. Era trend analyses combined exact fixed-three-run subsampling 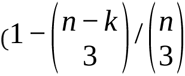 with 1,000-draw institution-clustered bootstrap intervals), deduplication excluding 761 shared SRA/ARCHS4 BioProjects, direct standardization across 35 common lines, 400-draw order-averaged Fairlie decomposition, Firth penalized logistic regression and institution-clustered logit models across submitter volume, layout, region and a frozen four-tier experimental-design taxonomy (blinded validation Cohen’s κ = 0.63–0.77; Supplementary Table 3).

Dual-donor allele decomposition modelled 87 split-swap series (92 pairs, 1,213 runs) and 19 multi-mixture series (174 runs) as a two-donor mixture of claimed line *A* and replacer *B*, confirming minor *B* alleles in consistent-arm runs at *α _B_*_, lo_ ≥ 0.01, LLR*_B_* _vs unrel_ *≥* 20 and margin *≥* + 20 over five unrelated control donors per run (0 false positives across 1,387 runs). Experimental arms across all 143 confirmed ARCHS4 split-swap pairs (138 series, 1,786 samples) were classified blind to identity calls and tested by within-series paired binomial tests; HEK293-family specificity compared 16 non-claimed HEK293-family split swaps against 74 other named-line swaps, across 1,096 eligible archive series, and via a two-sided Wald ratio-of-odds-ratios interaction test comparing HEK293-family versus HeLa-like takeover under stable engineering versus acute perturbation across 7,876 non-HEK293-claimed series. Logistic trajectories *f* (*t*)=[1 +((1 *−f*_0_) / *f*_0_) *e^−st^*]*^−^*^1^ were fitted to dated runs of GSE168644^49^ and GSE239275^52^, paired with raw-read driver-mutation pileups (mapping quality ≥ 20, base quality ≥ 13) and sex-chromosome expression (*XIST* and *RPS4Y1*, *DDX3Y*, *KDM5D*, *USP9Y*, *UTY*). Pre-existing resistance across 12 evaluable drug/hormone split swaps was queried against PRISM 24Q2^53^, GDSC2^54^ and DepMap 24Q4 Chronos^55^, reporting both compound percentiles and raw viability differences (*Δ* LFC = LFC_replacer_ *−* LFC_claimed_). Institutional persistence ordered consecutive ARCHS4 series of the same claimed line within each anonymized institution (1,702 pairs, 777 institutions; 0 shared accessions) using cell-line-stratified Mantel–Haenszel odds ratios, alongside longitudinal comparison of 571 returning versus 1,917 newly entering parent institutions across pre-2021 and 2021–2026 periods.

### Safeguards, literature linkage, differential expression and epigenome peak overlap

Problem-line status was checked against ICLAC (v14)^14^ and Cellosaurus^16^. Automated literature linkage queried NCBI E-utilities and GEO PubMed fields across all 8,688 ARCHS4 series and 1,194 SRA studies (65% recall against 100 manually traced studies), retrieving citations and retraction/correction notices from OpenAlex, PubMed and Crossref. Driver mutations across 11 same-organ studies (62 Cellosaurus drivers) and spotlight split swaps (Supplementary Table 6 sheet e3) were counted directly from aligned reads (mapping quality ≥ 20, base quality ≥ 13, depth ≥10; synthesized indels verified 100% recall for *CTNNB1* S45del and *EGFR* E746_A750del; GSE189625 normalized per 10 million human Q30 reads). Archive-wide differential expression across all 143 confirmed split-swap pairs, 141 line-matched clean perturbations and 141 random splits used PyDESeq2 (v0.5.4; Wald test, Benjamini–Hochberg FDR < 0.05 and |log_2_ fold change| > 1)^64^ on ARCHS4 v2.7 raw gene counts, compared by Spearman ρ against DepMap 24Q4 log_2_(TPM + 1) differences across 69 non-HeLa pairs (plus-one corrected empirical permutation *P* = (*b* + 1)/(*n* + 1) over 200 random DepMap lines, corroborated over 1,000 random lines on unshrunk log_2_(CPM + 1) differences [67 of 69 at *P* ≤ 0.01, 68 of 69 at *P* < 0.05]; individual case audits for GSE164326 [6,043 DEGs, ρ = 0.732, 200/200] and GSE168644 [6,298 DEGs, ρ = 0.79] used NCBI GEO unified gene counts versus ARCHS4 v2.7 counts [6,816 DEGs, ρ = 0.709, 197/200 and 8,068 DEGs, ρ = 0.672, 198/200] in Supplementary Table 5; PRJNA390137^62^ was quantified with Salmon v1.10.3^65^). RummaGEO exposure matched GSM lists across all 60,407 condition groups of RummaGEO v2.5^6^ requiring pure-arm condition pairs (32 swaps, 108 contrasts, up to 216 directional gene sets). ChIP-Atlas peak provenance evaluated 95 misidentified SRX (61 BioProjects, 496 GRCh38 MACS2 BED files, excluding generic epitope tags and HeLa-derivative candidates) under strict leave-one-BioProject-out matching requiring up to five cross-BioProject read-verified same-target reference peak sets per side^5^. Reference-free donor clustering (1,241 runs into 103 blocks) and multi-omic cross-assay provenance followed calibrated pairwise genotype likelihoods (Supplementary Table 6).

### Foundation-model representations and single-cell reference mapping

Hep G2 reference profiles and Spearman co-expression networks (2,005 pre-specified genes, |*r*| > 0.60, 100 random 63-series removals and 30-draw titrations across 274 series, plus complete read-adjudicated replication across 72 lines with ≥25 series and ≥3 rejected series on 2,000 external DepMap variable genes with 30 random removals per line) used series-averaged ARCHS4 log_2_(CPM + 1) profiles^2^ and univariate linear pathway models^66^ (Supplementary Table 5). BulkFormer-Atlas embeddings^10^ were computed for 90,904 read-called ARCHS4 samples and 1,672 DepMap 24Q4 models to evaluate nearest-prototype cosine ranks and UMAP geometry (16,281 samples across 9 high-exposure lines). Contextual 768-dimensional gene-token and pooled embeddings were extracted from frozen BulkFormer-Latest weights across 9 lines (79 marker tokens) and all 19,973 vocabulary genes across all 83 non-HeLa DepMap-matched lines with ≥30 consistent and ≥15 rejected ARCHS4 samples (9,451 samples for shift statistics; 9,318 eligible samples for top-25 [median AUROC 0.985, *P* = 3.3 × 10^−13^] and top-50 lineage-token AUROC evaluation), compared against raw 500-gene DepMap correlation (*r*_claim_) and margin (*r*_claim_ − *r*_best other_) across 7,423 matched samples from 76 lines (Fig. 4e and Extended Data Fig. 5e). For single-cell reference mapping, we first embedded 32 read-verified scBaseCount libraries spanning 16 cell lines (23 reference libraries including 5 bench swaps plus 9 held-out query libraries; QC ≥200 genes, ≥500 UMIs, <25% mitochondrial reads) using frozen Geneformer-V2-104M^63^ and a log1p 2,000-HVG 50-PC baseline on 1,500 authentic HCT 116 cells (PRJNA781454; Extended Data Fig. 5c). We then expanded to a 113-library, 35-line scBaseCount corpus (175,015 cells, ≤1,600 cells per library, joint HVG/PCA embedding: 60 clean reference, 7 bench-swap, 27 SRAgent-error and 19 BioProject-disjoint clean query libraries totalling 28,349 query cells across 19 lines, 18 globally BioProject-disjoint), scoring both exact-label and donor-group-merged recall across unscreened, bench-swap-removed, fully cleaned and 10 class-prior-matched random subsamples (Fig. 4f, Extended Data Fig. 5f and Supplementary Table 5).

### Benchmarks, expression pre-screen and statistics

Somalier (v0.2.19)^34^, NGSCheckMate^30^, bcftools gtcheck (v1.25)^39^ and CeL-ID^31^ received the 1,055-line panel at their default or 26,248-site external-tool union SNP sets (thresholds calibrated on 45 held-out runs) and were evaluated on 126 misidentified archive runs (remaining after excluding 24 runs meeting exonic multi-tool in-panel consensus; four runs matched by linegate proved to be genuine in-panel donors on genome-wide opposite-homozygote review, Supplementary Table 1 sheet i5) and 80 authentic controls, on a gold-standard donor-group-withheld benchmark masking each run’s entire true donor group across 137 known-identity runs (62 calibration-independent), and across 1,704 two-line mixtures (0–80% at 1× and 0.25× depth, contaminant in-panel or withheld). Component ablations varied verification paradigm (1-vs-1 versus 1-vs-1,055 thresholded or best-match), SNP site set (6.86M genome-wide versus 26,248 coding SNPs at ≥500 and ≥100 sites across 801 chromatin and 18 10x 3’-scRNA runs) and likelihood model (60:20:20 HWE LLR, capped/uncapped 50:50 LLR, AF-free PL and VAF concordance across 65 extreme monoallelic-heterozygote, 19 Ben-David targeted-panel, 350 high-aneuploidy and 250 high-MSI runs; Extended Data Fig. 6a). Base-conversion diagnostics tallied six strand-folded mismatch channels at strictly homozygous claimed-line sites (depth ≥4; ≥50 mismatch sites) across 13,823 archived eligible runs, 64 published ARCHS4 editing/4sU series and 1–40% synthetic conversion titrations across 60 authentic runs, defining transition asymmetry as |*S*_skew_| = |share(A>G/T>C) − share(C>T/G>A)| (Extended Data Fig. 6b). The DepMap expression pre-screen scored each ARCHS4 sample by its 500-gene Spearman correlation to the claimed model minus the best non-same-donor model (flagging series–line pairs when ≥2 and ≥50% of runs fell below margin 0.017; Extended Data Fig. 6d). Single-cohort proportions use two-sided 95% Wilson intervals; stratified estimates use frame-weighted Beta(*k* + 0.5, *n* − *k* + 0.5) posteriors (200,000 draws); all hypothesis tests are two-sided unless stated otherwise (the directional faster-replacer Monte Carlo test in Fig. 2b is one-sided).

## Data availability

All sequencing runs analysed in this study are publicly available in the SRA, ENA, DDBJ and GEO under the accessions listed in the text, figures and Supplementary Table 7. Complete lookup tables for the SRA probability sample, 2026 census, multi-assay cohorts (including all 176 bulk WGS/WXS studies), ARCHS4 (114,782 called samples), ChIP-Atlas (18,951 rows) and scBaseCount (437 rows), together with count reconciliations, spotlight case matrices and per-panel source data, are provided in Supplementary Tables 1– 8 and the project repository. No individual-level or per-site genotype calls of audited public runs and no HeLa genotype references are redistributed. Reference datasets were obtained from 1000 Genomes Phase 3, CCLE (PRJNA523380 and SNP6 array calls), DepMap 24Q4 (https://doi.org/10.25452/figshare.plus.27993248), PRISM 24Q2, GDSC2, ARCHS4 v2.7 (https://archs4.org), ChIP-Atlas, RummaGEO v2.5, scBaseCount (12 January 2026 release), Cellosaurus 57.0, ENCODE and the Mouse Genomes Project (REL-2112).

## Code availability

linegate (v0.2.0), implementing HTTP byte-range streaming, short-seed alignment, single-reference identity LLR scoring, homozygous foreign-fraction estimation, transition-skew base-conversion diagnostics, species *k*-mer screening and consensus reference construction, is available under the MIT licence at https://github.com/void-echo/linegate (preprint archive: https://github.com/void-echo/celltag), together with the open-access reference bundle (CC BY 4.0) and the rebuild-panel workflow for reconstructing array-backed references from source CCLE genotypes. Analysis and figure-generation scripts will be archived on Zenodo upon publication.

## Acknowledgements

This work was supported by the Strategic Priority Research Program of the Chinese Academy of Sciences (XDA0480102).

## Author contributions

D.W. and Q.L. conceived the study. D.W. designed and implemented linegate, constructed the reference panels and sampling frames, performed the archive audits, evolutionary selection and literature analyses, and drafted the manuscript. J.J. executed the independent ARCHS4 read scan, BulkFormer foundation-model analyses, ChIP-Atlas peak provenance and scBaseCount reference-mapping experiments. J.Q. and L.W. contributed to computational benchmarking and data curation. S.W. and Q.L. supervised the project and revised the manuscript. All authors read and approved the final manuscript.

## Extended Data

**Extended Data Fig. 1.**
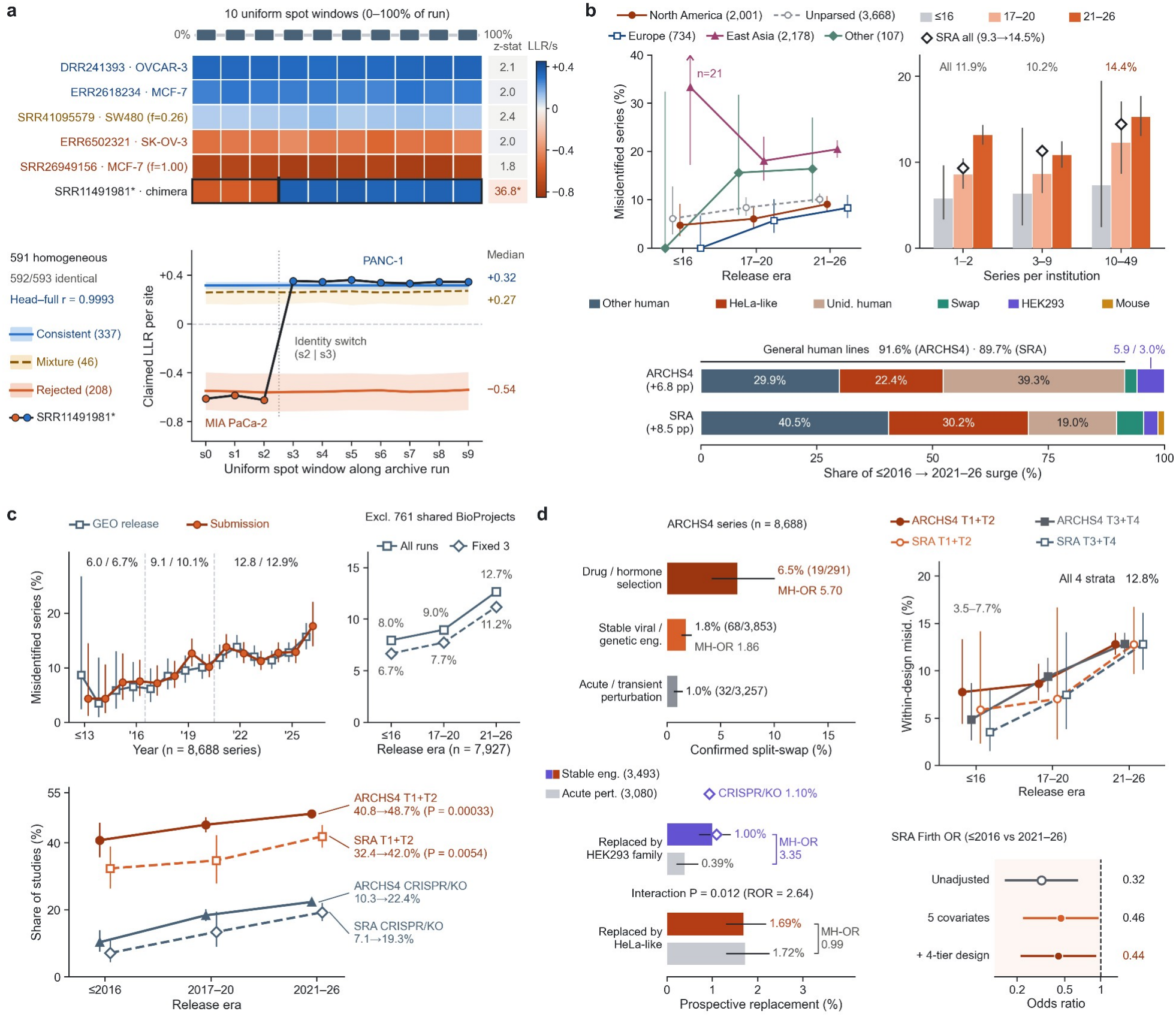
Within-run concordance and sensitivity of release-era trends. **a**, Per-site LLR across ten uniform windows in six representative runs (top; *z* measures standardized cross-window range; asterisk marks a concatenated chimera switching from MIA PaCa-2 to PANC-1 between windows 2 and 3) and cohort-wide trajectories across 593 callable runs (bottom; 592/593 opening-slice agreement, Pearson *r* = 0.9993; shading shows IQR). **b**, Misidentification rates across all 8,688 ARCHS4 series stratified by submitter region (top left: North America 2,001, Europe 734, East Asia 2,178 [7/21 in ≤2016, upper 95% Wilson limit 54.6%], Other 107 and Unparsed 3,668) and cumulative institutional volume (top right; open diamonds show SRA rates), plus donor-category shares of the ≤2016 to 2021–2026 surge (bottom; HEK293 family 5.9% in ARCHS4 and 3.0% in SRA). **c**, Annual ARCHS4 rates by GEO release versus BioProject submission year (top left), era rates after removing 761 BioProjects shared with SRA (top right; squares all runs, diamonds fixed 3 runs), and era expansion of high-selection (T1 + T2) and CRISPR/knockout designs (bottom; two-sided Cochran–Armitage trend *P* values). **d**, Archive-wide prospective split-swap incidence by experimental-design tier (top left; cell-line-stratified Mantel–Haenszel OR versus acute T3), prospective HEK293-family versus HeLa-like takeover across 7,876 non-HEK293 series (bottom left; donor-by-design interaction ROR = 2.64, Wald *P* = 0.012), within-design era trajectories across ARCHS4 and SRA (top right), and sequential SRA Firth era odds ratios before and after adjusting for five baseline covariates plus four-tier design (bottom right; 95% Wilson/Wald CIs).

**Extended Data Fig. 2.**
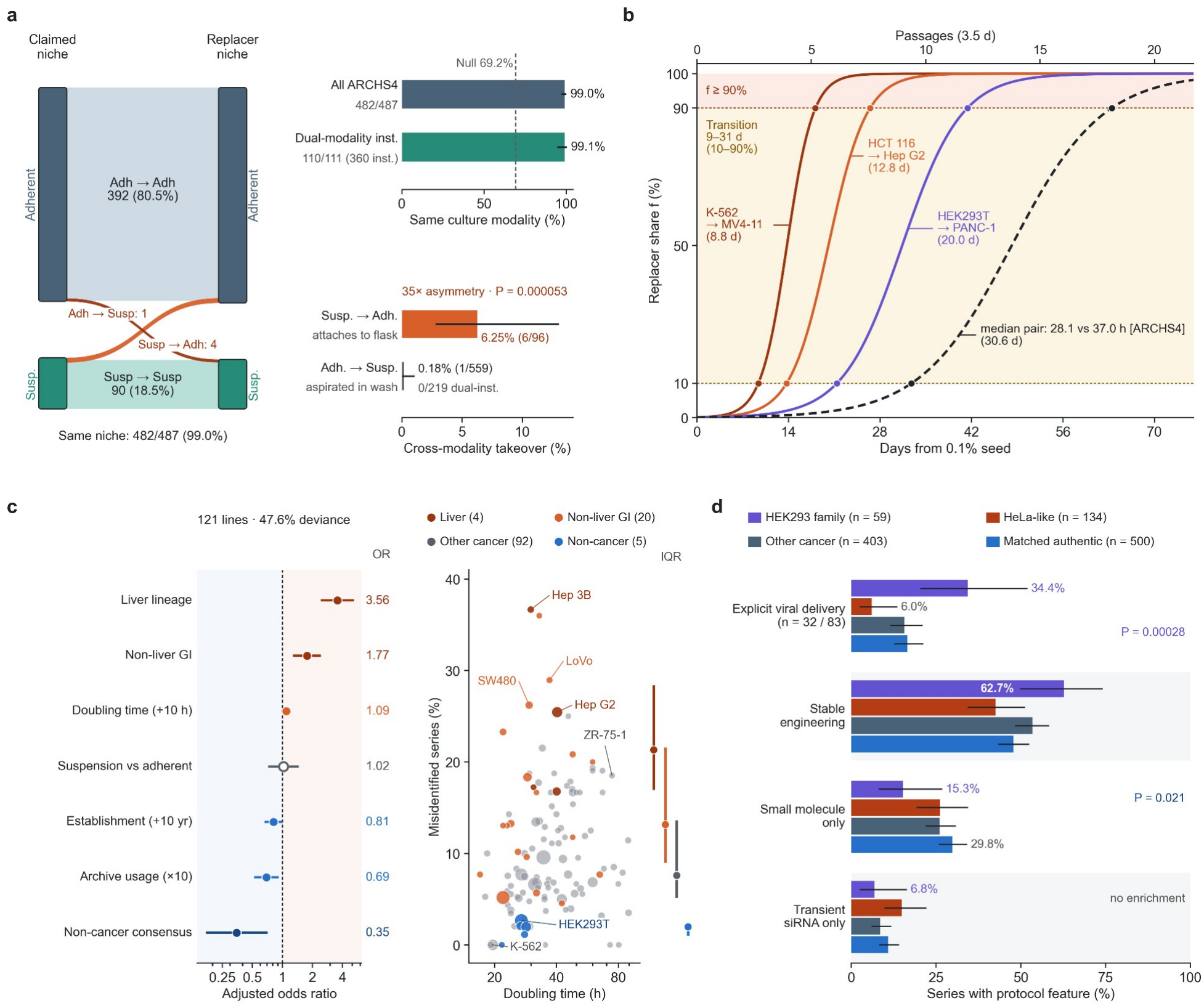
Culture niches, growth competition, line vulnerability and viral protocol specificity. **a**, Growth-modality concordance across 487 resolved non-HeLa ARCHS4 replacements (482/487 same modality; 110/111 within 360 dual-modality institutions versus 69.2% across 10,000 marginal-preserving permutations) and directional cross-modality asymmetry including block 1 (adherent→suspension 6/96 versus suspension→adherent 1/559, 35-fold, two-sided Fisher’s exact *P* = 5.3 × 10^−5^; 0/219 at dual-modality institutions; 95% Wilson intervals). **b**, Exponential competition trajectories starting at *f* = 0.1% for representative pairs and the median doubling-time gap across 467 non-HeLa ARCHS4 events (28.05 h versus 37.0 h; transition from 10% to 90% replacement in 8.8–30.6 days). **c**, Quasi-binomial regression of per-line misidentification rates across 121 frequently used lines (9,047 ARCHS4 series, 47.6% deviance explained; adjusted ORs and 95% CIs) alongside observed rates versus doubling time grouped by lineage (medians and IQRs). **d**, Experimental protocol features across 1,096 eligible ARCHS4 series stratified by replacing donor (95% Wilson CIs): explicit viral delivery (assessed in series with readable protocols: 11/32 HEK293 family versus 5/83 HeLa-like, two-sided Fisher’s exact *P* = 0.00028), stable engineering (37/59 HEK293 family) and small-molecule-only studies (9/59 versus 149/500 authentic controls, *P* = 0.021).

**Extended Data Fig. 3.**
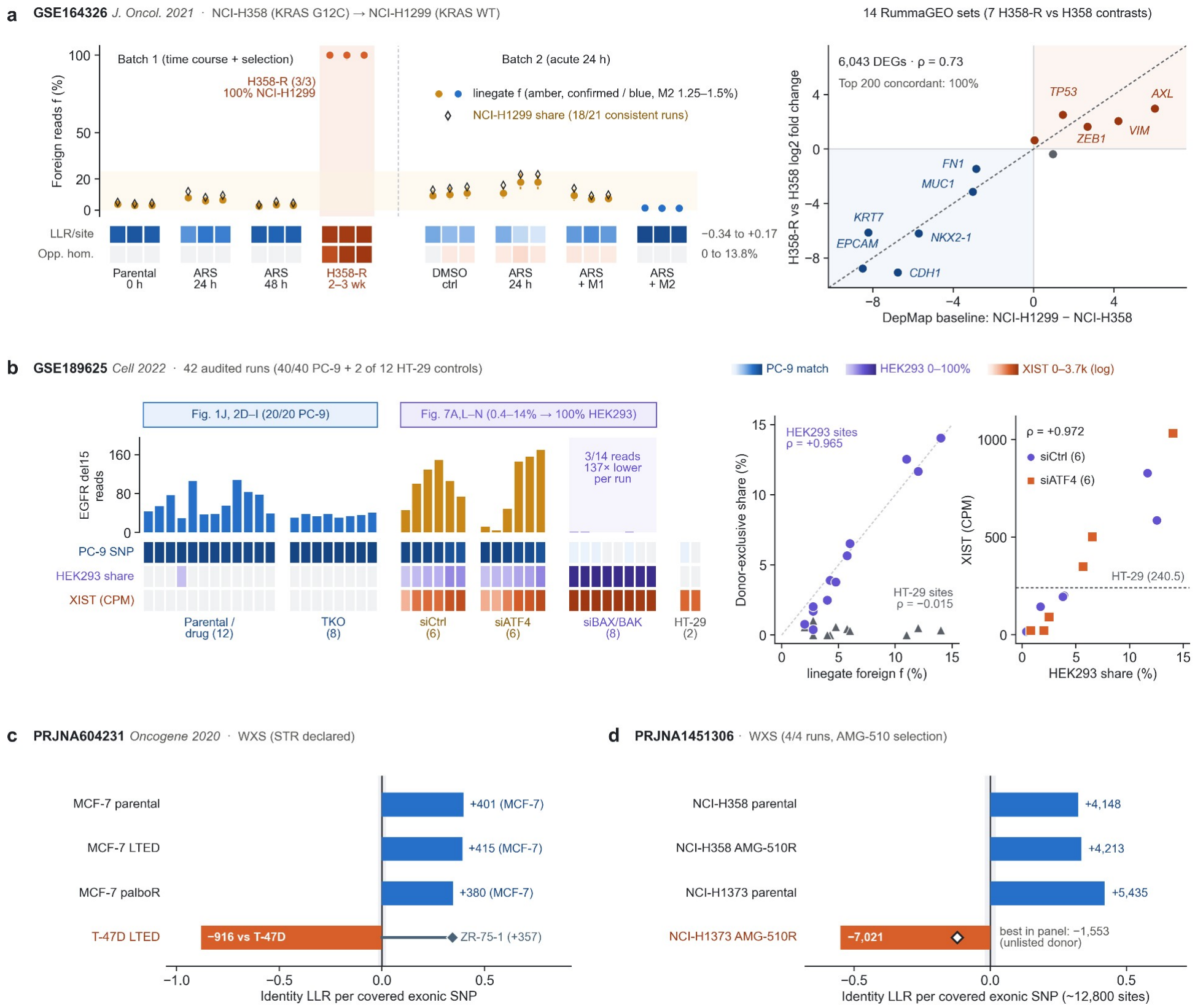
Longitudinal sweeps, minor-allele tracing and whole-exome resistance swaps. **a**, GSE164326 (*J. Oncol.*, 2021): foreign read fraction *f* (95% block-bootstrap CIs) and dual-donor NCI-H1299 fractions (open diamonds) across 24 NCI-H358 RNA-seq runs, showing confirmed latent NCI-H1299 in 18 of 21 consistent runs and complete NCI-H1299 takeover in all 3 ARS-1620-resistant H358-R runs, alongside transcriptome concordance with DepMap baseline differences (6,043 DEGs on NCBI GEO counts, ρ = 0.732, 200/200 top signs; 14 RummaGEO sets). **b**, GSE189625 (*Cell*, 2022): raw-read audit across all 40 PC-9 runs and 2 prespecified HT-29 controls showing authentic PC-9 in all 20 parental, drug and *BAX/BAK/BOK* triple-knockout runs, pure HEK293-family takeover in all 8 siBAX/BAK runs (*EGFR* E746_A750del dropping from 1,027/1,241 to 3/14 reads, or 620.8 to 4.5 per 10M human Q30 reads; 137-fold per run), and a 0.4–14% HEK293-family gradient across 12 siCtrl/siATF4 runs tracking HEK293-exclusive alleles (ρ = 0.965) and *XIST* (ρ = 0.972) but not HT-29 alleles (ρ = −0.015). **c,d**, Whole-exome sequencing (WXS) identity LLR per site in PRJNA604231 (*Oncogene*, 2020; STR reported, 3/3 MCF-7 authentic, T-47D LTED matching ZR-75-1 at +357 versus −916) and PRJNA1451306 (3/3 parental and resistant NCI-H358 authentic, AMG-510-resistant NCI-H1373 scoring −7,021 and unrepresented in the panel).

**Extended Data Fig. 4.**
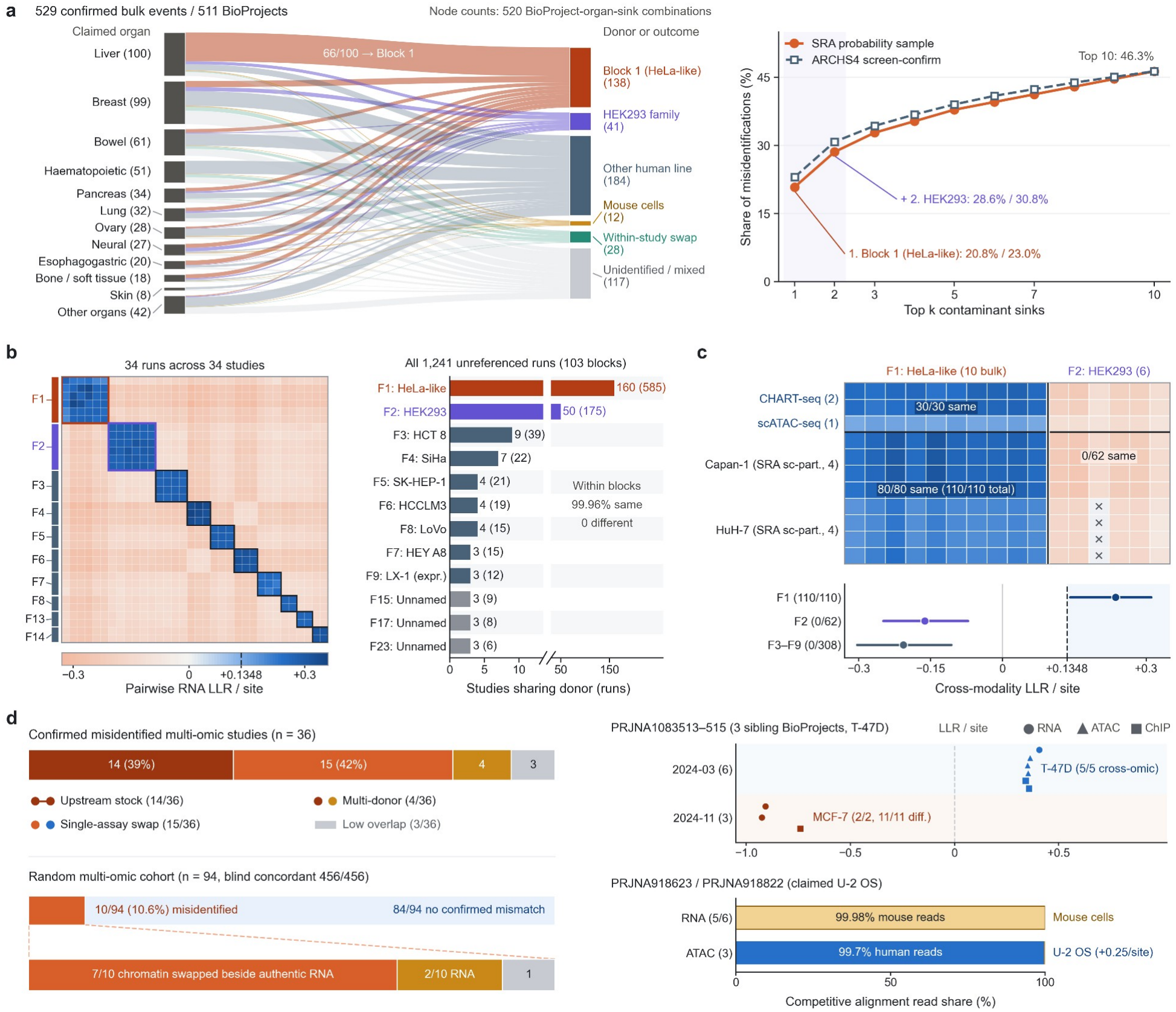
Donor convergence, reference-free donor blocks and cross-assay provenance. **a**, Flow of 529 confirmed bulk events (511 BioProjects; 520 BioProject–organ–donor combinations) from claimed organs to replacing donors (left; 66/100 liver combinations link to block F1) and cumulative share of the top *k* donors in SRA and ARCHS4 (right; F1 + HEK293 account for 28.6% and 30.8%; top 10 account for 46.3%). **b**, Reference-free pairwise RNA genotype LLRs across 34 representative BioProjects from 10 of 103 donor blocks (left; 1,241 unreferenced runs, 99.96% within-block concordance, 0 discordant pairs; same-donor threshold +0.1348/site at ≥1,000 shared sites) and top 12 multi-study blocks (right; F1 HeLa-like 585 runs / 160 BioProjects, F2 HEK293 family 175 runs / 50 BioProjects, F9 LX-1 by expression similarity). **c**, Cross-modality linkage of 11 rejected runs in the SRA single-cell partition against bulk F1 and F2 representatives (30/30 matches for single-cell CHART-seq/scATAC-seq and 80/80 for misclassified bulk runs; 0/62 against F2; crosses mark <1,000 shared sites; bottom shows medians and ranges). **d**, Multi-omic provenance across 36 confirmed misidentified studies (14 upstream stock swaps, 15 single-assay swaps, 4 multi-donor, 3 unresolved) and 94 random multi-omic studies (left; 456/456 blind concordant checks; 84/94 without confirmed misidentification, 10/94 confirmed including 7 chromatin-swapped beside authentic RNA), illustrated by batch-wide T-47D→MCF-7 replacement across PRJNA1083513–515 (top right) and mouse-RNA versus authentic human U-2 OS ATAC-seq in PRJNA918623/PRJNA918822 (bottom right).

**Extended Data Fig. 5.**
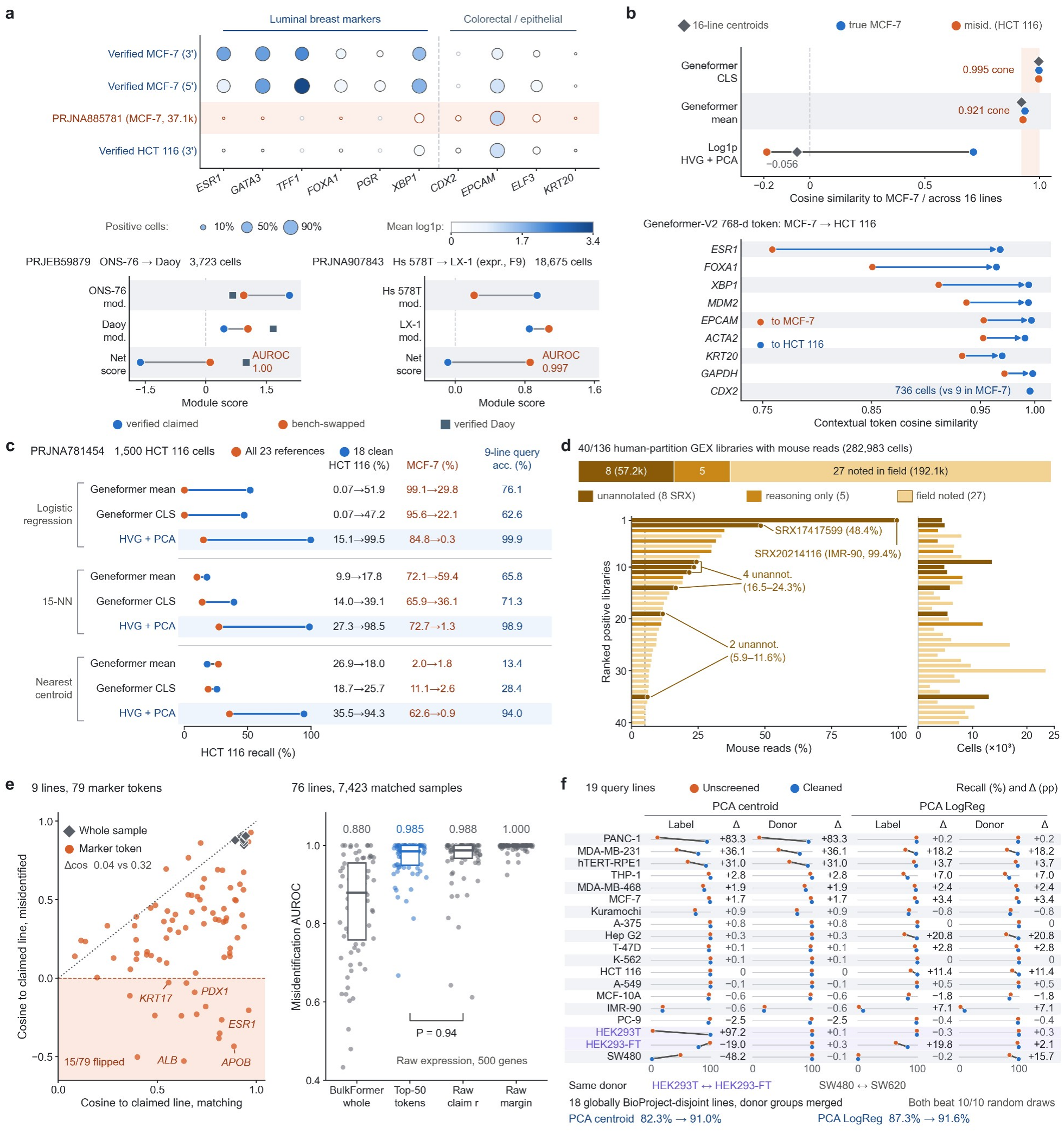
Single-cell marker reversal, embedding geometry and reference decontamination. **a**, Lineage marker expression in 37,060 cells labelled MCF-7 in PRJNA885781 versus verified MCF-7 and HCT 116 libraries (top), and 50-gene net module separation for PRJEB59879 (ONS-76→Daoy, AUROC 1.00) and PRJNA907843 (Hs 578T→F9/LX-1 by expression similarity, AUROC 0.997; bottom). **b**, Pairwise centroid cosines across 16 reference lines showing anisotropic cone compression in frozen Geneformer-V2-104M (CLS 0.995, mean 0.921 versus PCA −0.056; top) and gene-level contextual token shifts in PRJNA885781 (bottom). **c**, Cross-study classification of 1,500 HCT 116 cells (PRJNA781454) across three classifiers and three embeddings before (23 libraries) and after (18 verified libraries) removing five bench swaps, alongside cleaned 9-line query accuracy. **d**, Competitive alignment of 136 human-partition xenograft/co-culture libraries in scBaseCount detecting ≥5% mouse reads in 40 libraries (282,983 cells), 8 of which (57,163 cells) lacked mouse annotation in both structured fields and SRAgent reasoning. **e**, BulkFormer-Latest pooled embeddings (9 lines) versus 79 marker-gene tokens (left; 15 tokens crossing below zero) and head-to-head comparison of four unsupervised scores across 7,423 matched samples from 76 lines (right; median AUROC: pooled 0.880, top-50 lineage tokens 0.985, raw 500-gene correlation 0.988 [two-sided paired Wilcoxon *P* = 0.94], raw 500-gene margin 1.000). **f**, Exact-label and donor-group-merged recall across all 19 scBaseCount query lines (28,349 cells) before and after two-layer cleaning (18 globally BioProject-disjoint lines: PCA centroid 82.3% to 91.0%, logistic regression 87.3% to 91.6%, both beating 10/10 prior-matched random subsamples).

**Extended Data Fig. 6.**
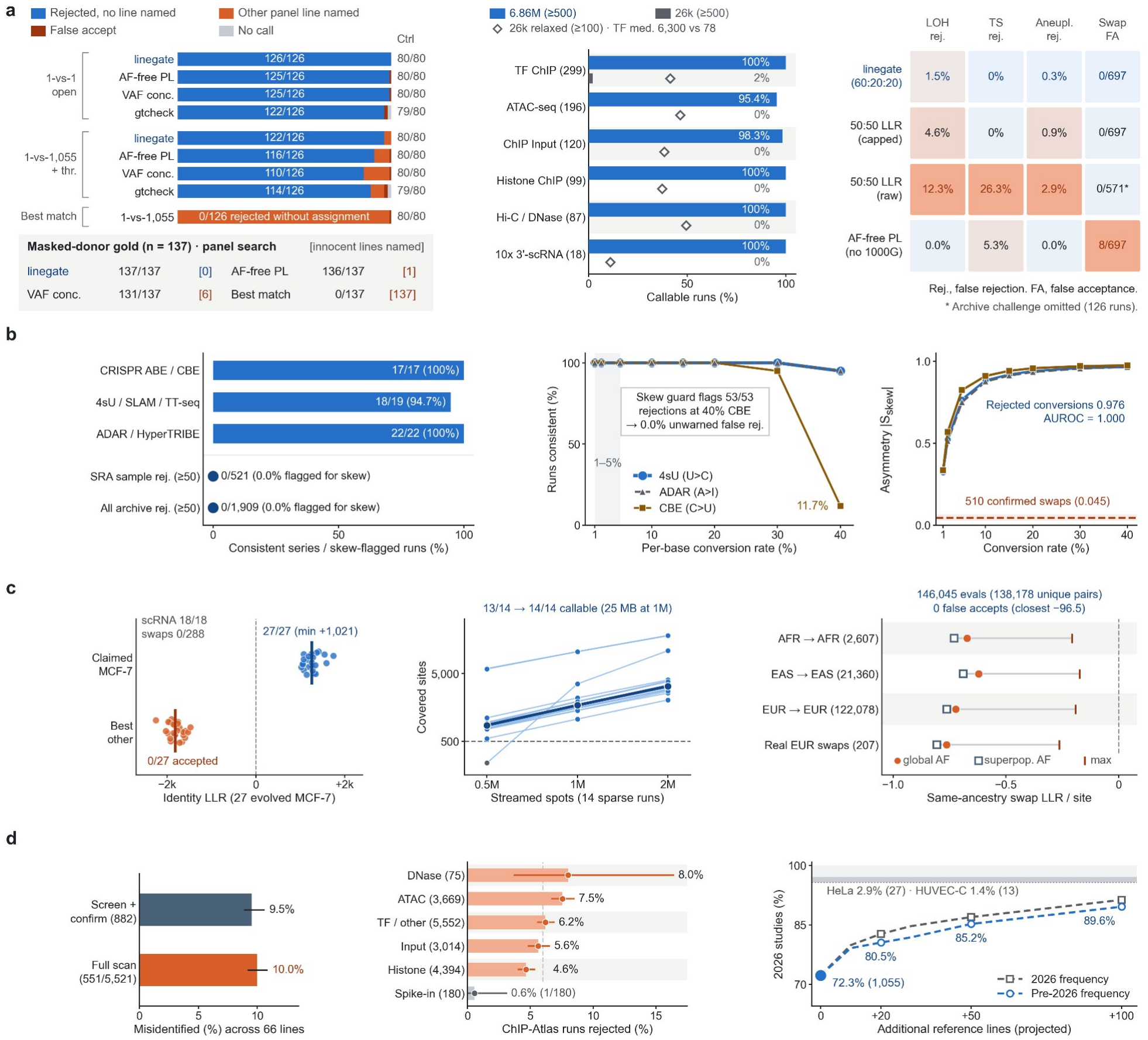
Component ablations, robustness stress tests and projected panel coverage. **a**, Component ablations across verification paradigm (left: 126 archive runs, 80 controls and 137 masked-donor gold-standard runs where linegate cleanly rejects 137/137 in both modes with 0 innocent lines named), SNP site set (middle: 6.86M genome-wide SNPs versus 26,248 external-tool SNPs across 801 chromatin runs [790/801 versus 6/801 at ≥500 sites; 341/801 at ≥100 sites] and 18 10x 3’-scRNA runs), and likelihood model (right: false-rejection rates on 65 extreme monoallelic-heterozygote, 19 Ben-David targeted-panel and 350 high-aneuploidy tumour runs, plus false-accept counts on 571–697 swaps). **b**, Base-conversion robustness: pass rates in published ARCHS4 editing/4sU cohorts and 0% skew flags in archived rejected runs (left), consistency across 1–40% synthetic conversion in 60 authentic runs (middle; 0.0% unwarned false rejection across all regimes), and strand-folded transition asymmetry separating 62 conversion-induced rejections (median 0.976) from 510 confirmed swaps (0.045; AUROC = 1.000; right). **c**, Robustness across 27 evolved MCF-7 strains (Ben-David et al.; 27/27 ULP-WGS, 18/18 scRNA-seq, 0/288 swaps accepted), spot-depth recovery of 14 sparse chromatin runs (14/14 callable at 1M spots), and 146,045 same-ancestry label-swap evaluations (0 accepted using global or AFR/EAS/EUR allele frequencies). **d**, Two-stage ARCHS4 audit versus full read scan (left), ChIP-Atlas rejection rates by assay subtype (middle; 95% Wilson intervals), and projected 2026 study coverage when adding non-CCLE consensus profiles ranked by pre-2026 or 2026 frequency (right; shaded bands mark 27 unassessed HeLa and 13 multi-donor HUVEC-C studies, ceiling 95.7%).

