## Supplementary Information for "Experimental selection amplifies cell line misidentification across public sequencing archives"


Ding Wang[1,2,#], Junru Jin[3,#], Jianbo Qiao[3], Leyi Wei[4,5], Shu Wu[1,2,*] and Qiang Liu[1,2,*]


### Reader Navigation Guide

Extended Data Figs. 1–6 appear at the end of the main manuscript. Supplementary Tables 1–8 are provided as eight separate Excel workbooks (Supplementary_Table_1.xlsx through Supplementary_Table_8.xlsx), each opening with a README worksheet containing a full sheet index, accounting notes and a column-by-column dictionary. No per-site genotypes, allele counts or submitting-institution identities are released, and no HeLa genotype reference is built, loaded or scored.

| Manuscript section or display item | Primary Supplementary Table(s) and key sheets |
| --- | --- |
| Scale across archives, ten-year trend and catalogues (Results 1; Fig. 1; Extended Data Fig. 1) | **ST2** (sheets a–c); **ST3** (a–b, g–i); **ST4** (a–b); **ST7** (0, a–k); **ST8** (a–b) |
| Experimental selection, viral carry-over, drug resistance and latent seeds (Results 2; Fig. 2; Extended Data Figs. 1–3) | **ST3** (c–f, j–l); **ST6** (e3) |
| Published case audits, split-swap differential expression, epigenome peaks and donor blocks (Results 3; Fig. 3; Extended Data Figs. 3–4) | **ST5** (f1, f1b, f2); **ST6** (a–d, e1–e3) |
| Derived resources, co-expression networks, BulkFormer and scBaseCount decontamination (Results 4; Fig. 4; Extended Data Fig. 5) | **ST5** (a–c5, d1–d5, e1–e2); **ST7** (f, h, j) |
| Single-reference gate (linegate), benchmarks, ablations and deposition policy (Results 5; Fig. 5; Extended Data Fig. 6) | **ST1** (a–h, i1–i5, j1–j2, k); **ST5** (a); **ST7** (0, g, i–k); **ST8** (a) |

### Supplementary Tables

**Supplementary Table 1 | Calibration of linegate, component ablations and comparison with four identity tools.** Runs of known identity and deliberate label swaps used to set thresholds (a_known_identity); the 1,056 entries of the reference panel (1,055 distinct lines across 996 biological donors; EFO-27 dual-profiled across SNP array and CCLE RNA-seq = 997 benchmark entries; noting 16 sparse profiles with $< 1,000$ sites and confirming GB-1 and PrEC LH as valid panel profiles; b_reference_panel); held-out validation across 138 runs (137/137 callable match; 62/62 calibration-independent consensus-line match, 61/61 also BioProject-disjoint from calibration), dual-assembly parity and species screening (c_holdout, c_assemblies, c_species); streaming cost on 40 public runs (d_streaming); per-run and summary comparisons of five tools on 126 misidentified archive challenge runs and 80 controls (e_out_of_panel_runs, e_out_of_panel_summary, e_removed_in_panel); chromatin benchmark runs (f_chromatin_runs), two-line RNA mixture accuracy (g_mixtures) and DNA-assay calibration (h_dna_calibration); component ablations across verification paradigm, SNP site set and likelihood model (i1_paradigm_ablation, i2_site_callability, i3_scorer_ablation); gold-standard masked-donor out-of-panel validation (i4_masked_donor_gold_bench: linegate 137/137 and 62/62 cleanly rejected with 0 innocent lines named) and opposite-homozygote forensic review of all 4 panel-named runs in sheet e (i5_t1e_4runs_forensic: all 4/4 confirmed genuine in-panel donors); six-channel strand-folded base-conversion diagnostics and 1%–40% titration (j1_editing_4su_skew, j2_conversion_titration); and the two-dimensional (LLR, $f$) deposition and archive-triage decision policy (k_decision_policy).

**Supplementary Table 2 | Sensitivity to the sampling of reads and to the alignment seed.** Per-run summaries across ten evenly spaced windows along each of 603 retrieved non-HeLa runs in Extended Data Fig. 1a (a_ten_windows, comparing opening-slice audit_call against sum_of_windows_call: 592/593 assessable agreement, whereas opening_window_call uses 1/10th of the audit read budget); calls before and after short-seed realignment ($k = 14$, $w = 5$) for all 2,493 rows (2,387 unique runs) with reads of 55 bp or less (b_short_read_realignment); and headline proportions and era odds ratios before and after realignment (c_headlines, noting the SRA denominator shift from 1,194 to 1,196 with 126 confirmed unchanged; main analyses use the frozen archived alignment).

**Supplementary Table 3 | Release era, study characteristics, experimental-design selection tiers and sensitivity analyses.** SRA era counts and baseline Firth regressions (a_era_counts, b_firth_regression); four-tier experimental-design era expansions, archive-wide prospective split-swap and donor-specific takeover rates, within-design era curves and sequential Firth summaries (c_design_era_expansion, d_prospective_risks, e_within_design_era, f_firth_design_models); Fairlie and Oaxaca-Blinder surge decompositions (g_fairlie_decomposition); full regression coefficients for SRA Firth and ARCHS4 institution-clustered logistic models (h_full_regression_models); fixed-3-run equalized-opportunity, single-CVCL, whole-series, deduplicated (excluding 761 shared SRA BioProjects) and common-line standardized sensitivity controls with institution-clustered bootstrap intervals (i_era_fixed3_dedup_sens); single- versus multi-line unit dissection and the formal HEK293 versus HeLa-like by design interaction test (j_selection_interaction_prism, ROR = 2.64, $P = 0.012$); raw PRISM viability log-fold-change sensitivity across 12 drug-selection swaps (k_prism12_raw_sensitivity, 7/7 targeted/hormone versus 0/5 cytotoxic/multi-kinase); and timing dissection of the 16 latent-seed series (l_latent16_timing).

**Supplementary Table 4 | Audit of inbred mouse strains.** Study-level calls for the 54 assessable inbred mouse RNA-seq studies scored against strains of the Mouse Genomes Project (a_studies) and cohort summary (b_summary).

**Supplementary Table 5 | Consequences for derived resources, epigenome atlases and biological foundation models.** Expression pre-screen performance against the complete ARCHS4 read scan (a_expression_prescreen); pooled expression of line-specific genes across 29 lines and 15 hepatocyte genes in Hep G2 (b1_reference_profiles, b2_hepatocyte_genes); co-expression network counts, example gene pairs, Hep G2 titration, real-pool placement and complete 100% read-adjudicated 72-line networks on external DepMap variable genes (c1–c5); complete 90,904-sample BulkFormer-Atlas nearest-DepMap summary (d1_nearest_depmap_90904), embedding neighbours and Hallmark pathway shifts (d2_embedding_neighbours, d3_pathway_scores); full-vocabulary (19,973-gene) BulkFormer-Latest contextual token shifts (9,451 samples) and lineage-token separability AUROCs (9,318 eligible samples) across 83 high-exposure lines (d4_bulkformer_token_83lines) plus head-to-head comparison against raw expression margins across 76 shared DepMap lines (d5_token_vs_raw_expr_76lines); two-layer scBaseCount single-cell reference-mapping decontamination macro summaries across raw and donor-group-merged scopes (e1_scbasecount_19line_macro) and complete 19-line × 4-track per-line results (e2_scbasecount_all19_per_line); per-pair DepMap concordance and 1,000-permutation empirical $P$ values for all 69 strict non-HeLa split swaps (f1_split_de_69pairs) with 143-pair cohort summary (f1b_split_de_143_summary); and strict leave-one-BioProject-out MACS2 GRCh38 peak overlaps across 95 misidentified ChIP-Atlas experiments (f2_chipatlas_lobo_95srx).

**Supplementary Table 6 | Donor blocks, species, cross-assay provenance and spotlight published-case verification.** The 103 reference-free donor blocks with Extended Data Fig. 4b block codes (a_donor_blocks); mouse and human-mouse mixture runs (b_mouse_runs); cross-assay calibration, 36 misidentified and 94 random multi-omic studies plus 86 blind concordant units (c1–c4); independent archive-scan block naming (d_archive_scan_naming); independent raw-read re-examination of six named cases without linegate (e1_named_cases, e2_case6_pairs); and the complete editorial verification matrix for all 13 spotlighted cases (11 published papers with official Crossref DOIs plus 2 paired multi-omic datasets; e3_spotlight_paper_matrix), providing DOIs, donor groups, affected versus unaffected figure panels or arms, and independent molecular verification.

**Supplementary Table 7 | Master catalogue and reconciliation of audited studies, series and samples.** Master accounting ledger reconciling archive-scanned definite calls (131,877) with released calls (131,722) across ARCHS4, ChIP-Atlas and scBaseCount (0_master_reconciliation); study-, series- and run-level lookup tables for the SRA probability sample (a_sra_probability_sample, 1,194 studies), ARCHS4 screen-then-confirm (b_archs4_screen_confirm, 1,103 combinations), unified August–November 2026 census (c_census_2026, 424 studies, 52 confirmed = 12.3%), chromatin (d1_chromatin, 114), complete 176-study merged bulk nuclear WGS/WXS cohort (d2_genome_exome, 18 confirmed biological swaps = 10.2% plus 6 submitter metadata swaps), random multi-omic (e1_multiomic, 94), single-cell (e2_single_cell, 146; e3_single_cell_downstream, 8), complete ARCHS4 read scan with explicit recommended-action triage field (f_archive_read_scan, 114,782 definite calls), recomputed 878-line risk table summing exactly to 114,782 (g_per_line_risk), secondary-resource presence (h_secondary_resources, 42), released ChIP-Atlas (i_chipatlas_catalogue, 18,951 SRXs with conservative review actions) and scBaseCount (j_scbasecount_catalogue, 437 SRXs, routing 57 unscored rows to review) catalogues, and unified stratified manual-confirmation summaries (k_unified_confirmation).

**Supplementary Table 8 | Sampling frames, exclusions and denominators across all cohorts.** Stepwise counts from the SRA metadata snapshot and external archive partitions to every cohort denominator, eligibility rule, exclusion, stratum and weight (a_frames, b_strata_weights), including the unified 52/424 2026 census, merged 176-study bulk nuclear WGS/WXS cohort, ChIP-Atlas archive-wide scan, scBaseCount archive-wide audit, and 920-study 2026 reference-panel coverage denominator.
